# The branching pattern of *Marchantia polymorpha* is mechanosensitive

**DOI:** 10.64898/2026.12.14.773827

**Authors:** Xinxin Zhang, Xin Ying Lee, Avery Rui Sun, Fei Yan, Jennifer Lauren Young, Yuchen Long

**Affiliations:** Department of Biological Sciences, National University of Singapore, Singapore; Mechanobiology Institute, National University of Singapore, Singapore; Department of Biomedical Engineering, College of Design and Engineering, National University of Singapore, Singapore, Singapore; NUS Research Centre on Sustainable Urban Farming, National University of Singapore, Singapore; Stanford Cardiovascular Institute, Stanford University School of Medicine, and Department of Materials Science and Engineering, Stanford University, Stanford, CA, USA; State Key Laboratory of Wheat Improvement, College of Life Sciences, Shandong Agricultural University, Tai’an, Shandong, China

## Abstract

Branching morphology is omnipresent throughout the plant kingdom and has fascinated botanists for centuries. While plant branching architectural hierarchy, underlying genetic regulation, and environmental response have been intensively investigated, the cellular regulation of branching geometry remains elusive. Here, we show that the two-dimensional branching architecture of *Marchantia polymorpha* is established by a multiscale growth coordination that is mechanosensitive. Branching angle of *Marchantia* thallus is responsive to substrate stiffness during early development and determines whole-thallus geometry. A global spatiotemporal re-orientation of cell proliferation and expansion causes the emergence of topological defects as “organizing centers” to trigger thallus shape transitions. Stiff substrates suppress cell proliferation, partially through Mp*CLE2* downregulation, and delay topological defect formation to alter final thallus morphology. Together, our findings illustrate a design principle by which plant modulates branching morphology with limited input, and provide a conceptual framework that connects cellular dynamics to organismal structure in adaptation to environmental changes.

## Introduction

In multicellular organisms, many body parts are organized into tree-like structures comprising numerous branches to facilitate space occupation, resource assimilation, biomass distribution, and structural integrity (Murray, 1927; Shinozaki et al., 1964; Godin and Sinoquet, 2005; Barthélémy and Caraglio, 2007; Palubicki et al., 2009; Prusinkiewicz and Barbier de Reuille, 2010; Petry et al., 2013; Dascenco et al., 2015; Conn et al., 2017; Eloy et al., 2017; Hannezo et al., 2017; Wang et al., 2022). Branching also represents a key step in the evolution of complex three-dimensional (3D) multicellular morphologies (Niklas, 2000). Unlike animal appendages, which superficially resemble branches off the body axis but develop through distinct processes involving programmed cell death (Fleury et al., 2013), branches in plant shoots and roots are often produced by axillary or lateral meristems, with the birth of new meristems initiating branch formation and duration of meristematic activity contributing to branch length (Vollbrecht et al., 2005; Li et al., 2024). Branched tree-like architecture is generated through reiterated formation and elongation of growth axes (White, 1979; Barthélémy and Caraglio, 2007).

To date, most knowledge in branching structures were derived from studying 3D growths of vascular plants (Murray, 1927; Honda and Fisher, 1978; Vollbrecht et al., 2005; Wang et al., 2022) and their architectural adjustments in response to environmental signals like light, gravity and wind (Moulia et al., 2006; Hamant, 2013; Eloy et al., 2017; Chen et al., 2023). Extensive investigations have identified conserved genetic regulatory mechanisms underlying branch formation and divergence, as well as important roles of tropic responses, hormonal signaling, and environmental cues (Wang et al., 2022; Li et al., 2025). Conversely, recent studies in oriented cell division and expansion, particularly in axillary meristem and lateral root primordia, and in moss shoots, have led to new findings in how secondary branches are dynamically established off the main body axis (Vermeer et al., 2014; Shi et al., 2016; Schütz et al., 2021; Abitbol-Spangaro et al., 2025). Despite these advances, the developmental plasticity and cellular regulation of branching geometry remain challenging to study in 3D.

*Marchantia polymorpha* is a small, creeping nonvascular plant that grows from disk-shaped gemmae via asexual reproduction into complex, branched thallus architectures on the substrate surfaces (Bowman et al., 2017), allowing stereotypical branching patterns to be studied largely in 2D (Shimamura, 2016). *Marchantia* thallus branches periodically and dichotomously with a characteristic interval between successive bifurcation events termed plastochron, which is generated by the bifurcation of the apical meristem located in a concave structure at the tip of each branch called the apical notch (Hirakawa et al., 2020; Hirakawa, 2022). The iterative bifurcations generate a seemingly symmetric and self-reproducible branching structure, which may represent one of the simplest branching patterns in plant evolution (Yun et al., 2025). Together with its small stature, morphological variability, and accessibility for microscopy, it provides an attractive system for studying branching patterns and their plasticity.

Here, we established an integrated approach to determine the tissue zonation pattern and the branching architecture of *Marchantia* thalli *in vivo* and elucidated their distinct branching patterns on substrates with different stiffness while maintaining a reproducible developmental trajectory. An L-system model faithfully recapitulated the empirical observations and demonstrated that branch length primarily contributes to overall tissue size, whereas mechano-sensitive modulations of early branching angles can determine final tissue geometry. Cell proliferation and growth orientation analyses revealed the deterministic role of coordinated tissue expansion orientation and emergence of growth field topological defects in stiffness-induced tissue shape transitions. We further found that *CLAVATA3/EMBRYO SURROUNDING REGION-related2* (Mp*CLE2*), a homolog of *AtCLV3*, is downregulated on stiffer substrate, and confers stiffness-induced reduction of cell division rate and growth re-orientation in mechanosensitive patterning of *Marchantia* branch formation. Together, we postulate a basic design principle of development where local interplays between growing cells collectively allow thallus shape reproducibility and plasticity in achieving complex branching patterns.

## Results

### Dynamics of *M. polymorpha* thallus growth

To date, it remained technically challenging to quantitatively reconstruct *Marchantia* thallus morphology, its branched architecture and growth dynamics over long growth periods. To overcome these challenges, we established a geometrical analysis procedure using time-lapse live imaging of *Marchantia* thalli to track their complex tree-like structure through successive rounds of bifurcation and elongation up to the sixth order of branches that we termed Plastochron 6 (P6) by convention (Solly et al., 2017). Specifically, we extracted the skeleton of the branched thallus as a 2D self-overlapping binary tree of straight segments (Figure 1a), and found that the dynamics of thallus geometry is highly reproducible between individuals (Figures S1a-1c). Quantification further confirmed a two-phase dynamics: between P1 and P4, there was a clear progressive increase in branch lengths *L*, accompanied by a progressive decrease of branching angles *θ* with a consistent asymmetric pattern (Figures 1f, 1g, 1h). This architecture contrasts with the self-similar tree geometry with uniform branching angle and exponentially scaling branch lengths (Enquist et al., 1998; FERRARO et al., 2005; Godin and Ferraro, 2010) or the self-avoiding 2D binary trees that require branch shortening (Figure S1f) (Pons, 2013), and indeed we observed thallus self-overlap starting from P4 (Figure 1b). After P4, the means of *L* and *θ* appeared to reach constant target values but their variability augmented (Figures 1g, 1h). Meanwhile, the branch tip radius *r_n_*, which quantifies the distance between the farthest end of the branch in each plastochron *n* to the thallus center (Figure 1c, 1f), continuously increased with plastochron number (Figure 1i) and correlated with total branch length 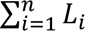 up to that plastochron (Figure S1d), indicating a continuous outward expansion of the thallus. When plotted against its origin-to-tip angle *φ*, the four longest radii were distributed roughly between 45° to 180° (Figure S1e). Additionally, with increasing thallus radii, the origin-to-tip angle *φ* of successive branches converged, indicating that the branches acquired more persistent growth orientations (Figure 1j). Thus, despite the seemingly simple dichotomous branching pattern, the *Marchantia* thallus tree-like structure is neither self-similar nor symmetric.

**Figure 1.**
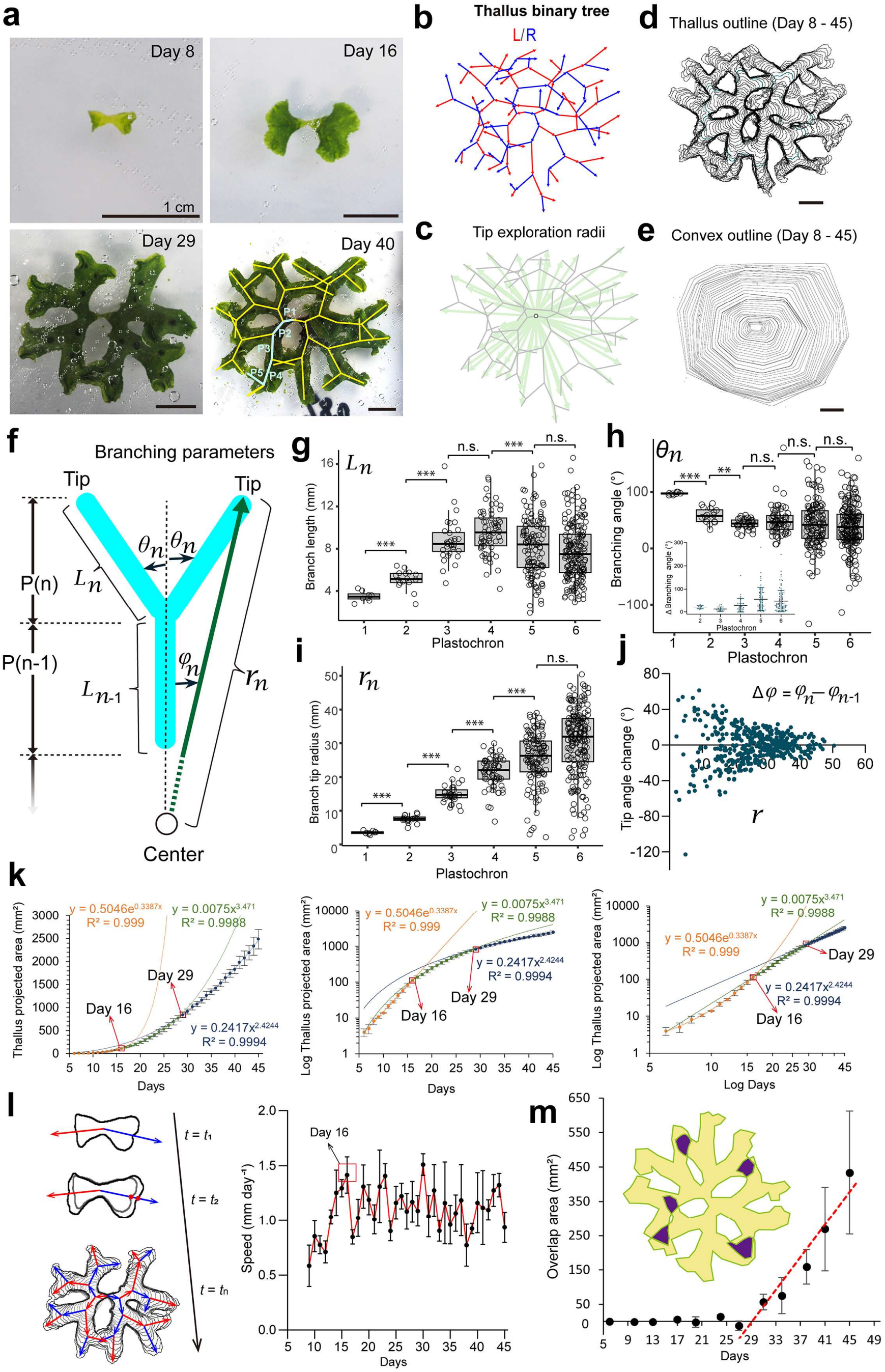
Geometrical analysis reveals dynamic branching patterns in *Marchantia* thalli over long tracking period. **a**, Tracking of the thallus branching pattern of *M. polymorpha* accession Tak-1 grown on flat medium surface complemented with 0.8% agar at different time points, and skeletonization of the tissue on 40-day-old thallus. Thallus branching order depicted by plastochron levels (P). Gemmae remain dormant until removal from the gemma cup, at which point they germinate. Day 0 was defined as the day when gemmae were transferred from gemma cups onto the growth medium. **b**, Binary tree structure of the same thallus shown in (**a**) revealing intense overlaps from plastochron 4 onwards. Red: left-turning branches (L); Blue: right-turning branches (R). **c**, Branch tip radius *r*. The green arrows show the distances from the thallus center to the skeleton endpoints of the terminal plastochron. **d**, **e**, Thallus expansion represented by the tissue outline (**d**) and convex hull outline (**e**) from 8 to 45 DAS. Each line reflects outline per day, fused tissue outlines in (**d**) indicate thallus overlap during growth. The blue line reflects the outline at 29 DAS. **f**–**j**, Quantifications of thallus geometrical properties. Schematic illustration of measured parameters in thallus (**f**) and measured values (**g**–**j**). *L*_n_: branch length in each plastochron P(n) (**g**). *θ*_n_: branching angle of each plastochron (**h**). *r*_n_ : branch tip radius of each plastochron (**i**). φ_n_ : origin-to-tip angle of each plastochron; Δφ: angular difference between consecutive plastochrons, quantified in (**j**). The lower and upper whiskers in (**g–i**) extend to the most extreme data points within 1.5 times the interquartile range. The lower boundary, middle line and upper boundary of the box plots represent the 25th percentile, median and 75th percentile, respectively. *N* = 4 thalli in (*L*_n_), (*θ*_n_), (*r*_n_), n = 8 (P1), n = 16 (P2), n = 32 (P3), n = 64 (P4), n ≥ 126 (P5, P6). Δ branching angle depicts the asymmetry between each pair of branches from one parent branch, n = 8 (P2), n = 16 (P3), n = 32 (P4), n ≥ 63 (P5, P6). Asterisks indicate significant differences between different plastochrons (Welch’s *t*-test, \*\**p* < 0.01, \*\*\**p* < 0.001, n.s., not significant). **k**, Projected thallus area on linear scale, logarithmic scale, and in log-log plot showing switches between exponential and power-law modes of growth. Values are means ± standard deviations (SD; N = 4). The orange, green and blue curves represent the exponential (orange dots), power-law (green dots) and power-law (blue dots) fits on 0.8% agar, with transitions on 16 and 29 DAS. Fitted regression equations and coefficients of determination are as depicted. **l**, Linear velocity of thallus elongation along the growth direction over time. Schematic depicts the growth velocity measurement by overlaying successive thallus outlines on the network-like skeleton (left). The time of the growing front on each outline was determined from successive time points (*t*_1_,…,*t*_n_). The red dots correspond to the intersections of the thallus front with the skeleton at successive time points. Elongation velocity was calculated as the change in elongation length between two consecutive time points divided by the corresponding time interval (right). Values are means ± SD (N ≥ 3). **m**, Thallus overlap area over time. Values are means ± SD (N ≥ 3 thalli sacrificed and dissected for each time point).

To examine the 2D tissue expansion dynamics, we measured daily thallus projected area, which characterizes its substrate coverage, and the convex hull area, which represents the “territory” it occupies (Figures 1d, 1e), and found that *Marchantia* thalli undergo a stereotypical sequence of growth mode switches. The whole-thallus growth pattern quantified by projected thallus area revealed an exponential growth trend during the juvenile phase up to 16 days after sowing (DAS), which corresponded to the P2-to-P3 transition (Figures 1k, 2m, S1g). This recapitulated a previous study showing exponential thallus expansion during the first 16 DAS (Solly et al., 2017). Following this, growth shifted from exponential to a power-law regime (Figure 1k). Based on its dichotomous branching behavior, *Marchantia* thallus expansion appears to be driven separately by branch doubling and branch elongation. We asked if the growth mode switch reflected a rebalance of these two processes and examined the elongation velocity of each branch. We found that branch elongation accelerated till around two weeks after sowing, when it plateaued and coincided with the P2-to-P3 branching transition (Figure 1l). Therefore, the combined effect of saturated branch elongation velocity and branch doubling may account for a faster-than-linear but slower-than-exponential growth mode with an apparent power-law dynamics. After thallus self-overlap around one month (Figure 1m), which coincided with the transition between P4 and P5 (Figure 2m), the projected thallus area continued the apparent power-law growth mode albeit slower (Figure 1k), and the onset of self-overlap likely contributed to the further reduction in the growth rate under power-law regime.

**Figure 2.**
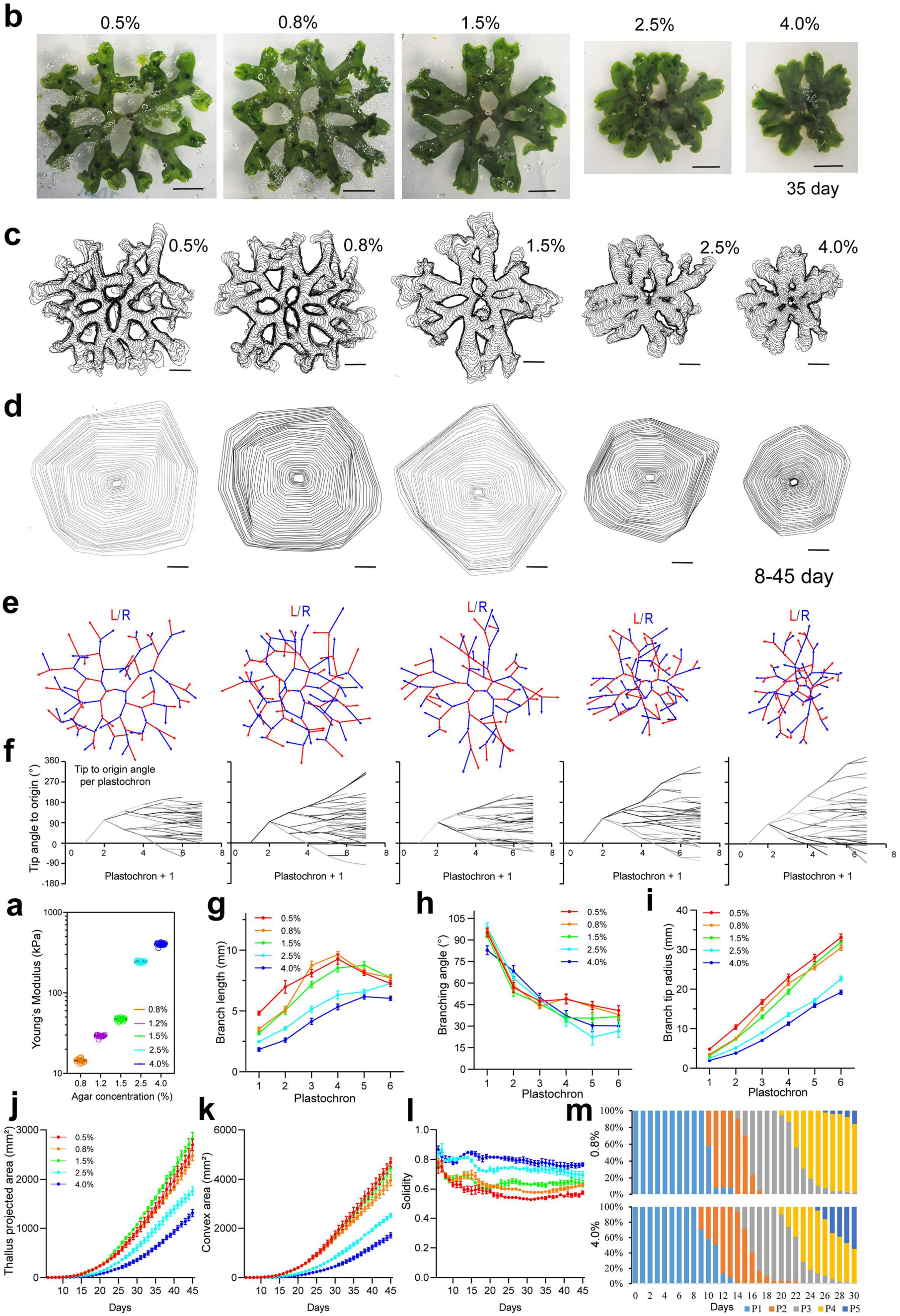
Substrate stiffness affects branching architecture and geometry of the *Marchantia* thallus. **a**, The Young’s moduli of the growth media with different agar concentrations. Values are means ± SD (*n* ≥ 15). *E* = 14.47 ± 0.86 kPa, 29.23 ± 0.93 kPa, 47.06 ± 1.88 kPa, 244.10 ± 7.03 kPa, 404.80 ± 13.83 kPa for 0.8%, 1.2%, 1.5%, 2.5% and 4.0% agar media, respectively. **b**, Representative images of 35-day-old Tak-1 thallus grown on normal (0.8%), low (0.5%) and dense (1.5%, 2.5% and 4.0%) agar media conditions. **c**, Tissue outlines of thalli grown on media with different agar concentrations. Tissue outlines of thallus growth from 8 to 45 DAS. Each line reflects tissue outline per day. **d**, Convex hull dynamics of thallus growth on different media. Convex hull outline from 8 to 45 DAS. Each line reflects convex hull outline per day. **e**, Binary tree structure of thallus grown on different media. Red: left-turning branch (L); blue: right-turning branch (R). **f**, Distributions of origin-to-tip angles for each plastochron in thallus grown on different media. **g**–**i,** Substrate stiffness influences the branch length (**g**), branching angle (**h**) and branch tip radius (**i**) in each plastochron. Values are means ± standard errors of mean (SEM; *N* ≥ 3 thalli); n ≥ 6 (P1), n ≥ 12 (P2), n ≥ 24 (P3), n ≥ 48 (P4), n ≥ 84 (P5, P6). **j**–**l**, Daily growth dynamics of thalli (6 to 45 DAS) on media with different agar concentrations (0.5%, 0.8%, 1.5%, 2.5%, 4.0%). Projected thallus area (**j**), convex area (**k**) and solidity (**l**) over days. Values are means ± SEM (N ≥ 3). **m**, Distributions of plastochron progression rate during thallus development on different agar media. Scale bars, 1cm (**b**-**d**).

### Substrate stiffness shapes *Marchantia* branching architecture

*M. polymorpha* is known for its environment-dependent polymorphic plasticity (Shimamura, 2016). To investigate the potential effects of substrate mechanics on *Marchantia* morphology, we systematically varied the substrate stiffness by adjusting agar concentration over a broad range. Using nanoindentation, we verified that higher agar concentration contributed to higher substrate stiffness by Young’s modulus measurements (Figure 2a). Compared to the reference substrate supplemented with 0.8% agar, *Marchantia* grown on softer substrates favored slender, long-branched, far-reaching expansions, and a partially self-overlapping morphology with relatively low substrate surface coverage (Figures 2b-2e, 2g, 2j-2l, S6b, S6d). In contrast, plants grown on stiffer substrates with up to 4.0% agar were not only noticeably smaller, but also shifted its growth strategy toward a stalkier and more compact structure, with increasing substrate coverage and higher geometrical solidity at early stages (Figures 2b-2e, 2g, 2j-2l, S6b, S6d). Moreover, we noticed that softer media promoted a more even spatial distribution of branch tips, whereas on stiff media branch tips were more clustered within thallus interior but peripheral tips became largely confined to discrete regions, especially at P4 (Figures 2e, 2f, S2).

To identify the growth processes underlying these global morphological changes, we analyzed thallus skeletal structures and growth dynamics and found that, surprisingly, many growth-related parameters remained largely unaffected across all substrate stiffnesses: temporal progression of plastochrons were largely unchanged (Figure 2m); the exponential-to-power-law growth mode shifts of both thallus projection and convex hull areas were conserved (Figure S3, S4); although all branches generally shortened on stiffer media, the trend of progressive branch lengthening and thallus expansion at each plastochron persisted up to P4 (Figures 2g, 2i, S5a-5d); and the overall anticorrelation between branch length and branching angle across all plastochrons was also preserved (Figure S5e). The major differences lied only in two processes: the relative growth rate of thallus area exhibited a stiffness-imposed reduction with fluctuations only within first two weeks of growth (Figures S6c, S6e); and branching angle particularly at P2 progressively widened on stiffer media (Figure 2h, S5a-S5d). These suggest that, despite the general influence throughout thallus growth, the strongest morphological impact by substrate stiffness can be traced to early development.

In a recent report, agar concentration was also demonstrated to affects substrate water availability and can impact plant regenerative growth modes (Kareem et al., 2025). We asked whether the changes in *Marchantia* branch architecture caused by agar concentration were attributed to water availability or substrate stiffness, and cultivated gemmae on media containing 0.8% agar supplemented with sorbitol to impose different levels of osmotic stress. Although branch lengths were substantially reduced with increasing osmotic stress even below that observed on 4.0% agar medium, branching angles remained unchanged (Figure S7). Thus, although branch length was highly sensitive to osmotic stress and may also respond to substrate mechanical properties, branching angle was insensitive to water availability and responded specifically to substrate stiffness.

### Branching angle is a key determinant of thallus geometry

To understand how iterative branching algorithms and substrate stiffness-induced branching perturbations may specify thallus morphology, we implemented a 2D L-system modeling framework (Boudon et al., 2012; Godin and Boudon, 2025; Oyarte Galvez et al., 2025) for the tree-like thallus branching pattern (Lindenmayer, 1971; Prusinkiewicz and Lindenmayer, 2012). Since the timing of thallus branching appeared insensitive to substrate stiffness (Figure 2m), we focused on the effect of the orders of branching. We modeled the thallus structure as a rooted binary tree, with the interpreted stalk attachment site to the mother plant as the tree’s root, and attempted to distinguish the effects of branching angle and branch length over 6 orders of branches. First, we found that branch length and branching angle separately contributed to convex hull size: trees with progressively longer branches per plastochron generated larger convex hulls, while trees with 60° branching angle created the largest and 90° the smallest convex hulls (Figure 3a, 3b). In contrast, convex hull shape was solely determined by branching angle, with dodecagonal convex hulls at 30°, hexagonal at 60° to 75°, and rectangular at 90° (Figure 3a). The polygon class of the convex hulls generally increased with higher orders of plastochron (Figure 3c) like experimental observations (Figure 2d). Additionally, branching angle modulated branch density within the convex hull, with lower branching angles leading to higher branch density closer to the periphery, while larger branching angles causing higher branch density near the center (Figure 3a). This phenomenon is reminiscent of the branch compactness difference triggered by substrate stiffness (Figures 2b, 2e), and suggests that branching angle may contribute to local substrate coverage rate of *Marchantia* thallus.

**Figure 3.**
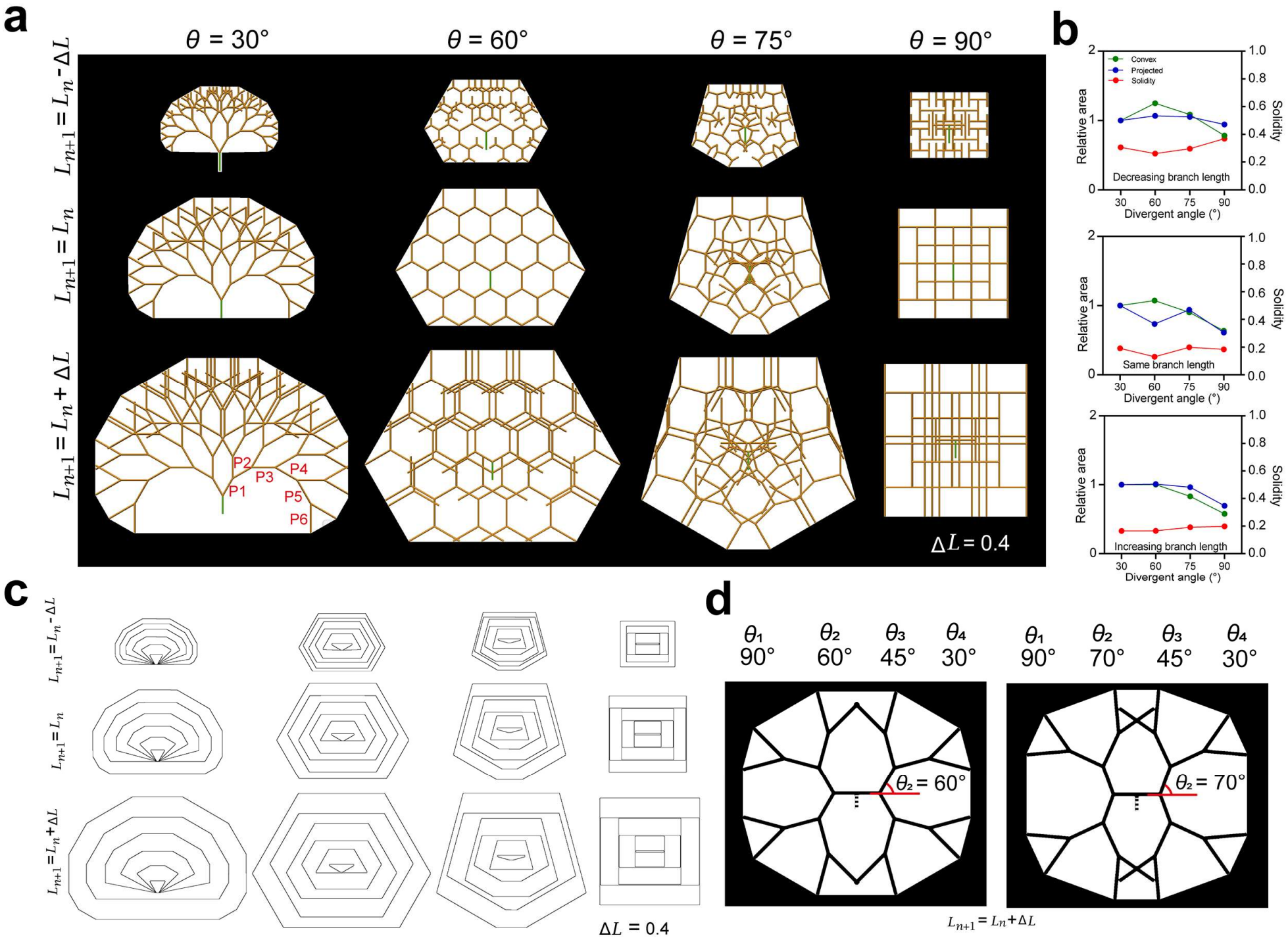
Branching angle is a key determinant of convex hull geometry. **a**, L-system simulations of binary trees with different rules for branch length and branching angles per plastochron (P1∼P6). Convex hulls of bifurcation growth models generated by varying branch length and branching angle. (Left to right) Symmetric and constant branching angle *θ* at 30°, 60°, 75°and 90° for all branches. (Top to bottom) Branch length decreases, is constant, or increases by Δ*L* = 0.4 in each plastochron. Convex hull is depicted as the white polygonal area on black background. The green line represents the stalk connecting to the mother plant with *L* = 1 unit length, and is not included for convex hull analyses. **b**, Plots of relative projected area, convex hall area and solidity versus the branching angle from simulations. The projected area and convex area at a branching angle of 30° were used as the respective references for each branch length rule. The solidity was calculated as the ratio of projected area to convex hull area. **c,** The convex hulls of branching structures at each plastochron from the simulations in (**a**). **d,** Convex hulls of bifurcation growth models with increasing branch lengths and decreasing branching angles, with the difference of P2 branching angle at 60° or 70°, which mimic the *Marchantia* branching patterns. In the models, branch length increased by 0.4 at each plastochron.

We next tested the morphological significance of decreasing branching angle per plastochron. First, we found that, compared to consistent branching angle with branch-lengthening condition (Figure 3a), simultaneous branch lengthening and branching angle reduction delayed the occurrence of tissue overlapping from P3 to P4, thereby maximizing outward expansion before overlap becomes unavoidable. Finally, we mimicked stiffness-induced branching angle increase only at P2 from 60° to 70°, and observed more prominent self-overlaps and less homogenous P4 branch tip distribution, leading to more uneven gaps at thallus periphery (Figure 3d) similar to experimental observations (Figures 2b, 2c, 2e). This demonstrated a propagating effect of earlier branching defects in final morphology, which may explain why substrate stiffness-induced branching angle alterations had strongest effect during early thallus development.

### Substrate stiffness attenuates the induction of cell division-associated genes

Since substrate stiffness caused significant morphological changes as early as 2 DAS (Figures S6a), we argued that *Marchantia*’s adaptation to substrate stiffness occurred in very early developmental stages. To capture early transcriptomic changes, we collected 0 to 6-day-old gemmae from media with 0.8% and 4.0% agar, respectively, for RNA sequencing (RNA-seq) analysis. Principal-component analysis (PCA) revealed clear separation between soft and stiff media, with PC1 representing thallus developmental progression and PC2 responses to substrate stiffness change (Figure 4a). In each condition, separation was most prominent between sowing to 3-day-old plants with a delayed transcriptomic progression on stiff substrate, suggesting early adaptive responses with persistent long-term effects (Figure 4a). Analysis of differentially expressed genes (DEGs) revealed higher numbers of both upregulated and downregulated genes on stiff substrate within the first day, with 378 upregulated and 303 downregulated DEG exhibiting unique responses (Figure 4b). Gene ontology (GO) terms associated with cell proliferation like cyclin-dependent kinases, DNA replication, and microtubule regulations were specifically downregulated (Figure 4c). We next examined the expression of core cell cycle regulation genes, including Mp*CYCD;1*, Mp*CYCB;1*, Mp*CYCA* and Mp*CYCD;2* (Romani et al., 2026), which showed increasing expressions over 6 days on soft medium and displayed reduced upregulation on stiff medium (Figure 4d). Consistent with previous report of minimal Mp*CYCB;2* expression in regeneration and sporeling germination (Romani et al., 2026), we observed similarly low expressions during gemma growth on both media (Figure 4d). Together, these results suggest that *Marchantia* cell proliferation is responsive to substrate mechanical cues.

**Figure 4.**
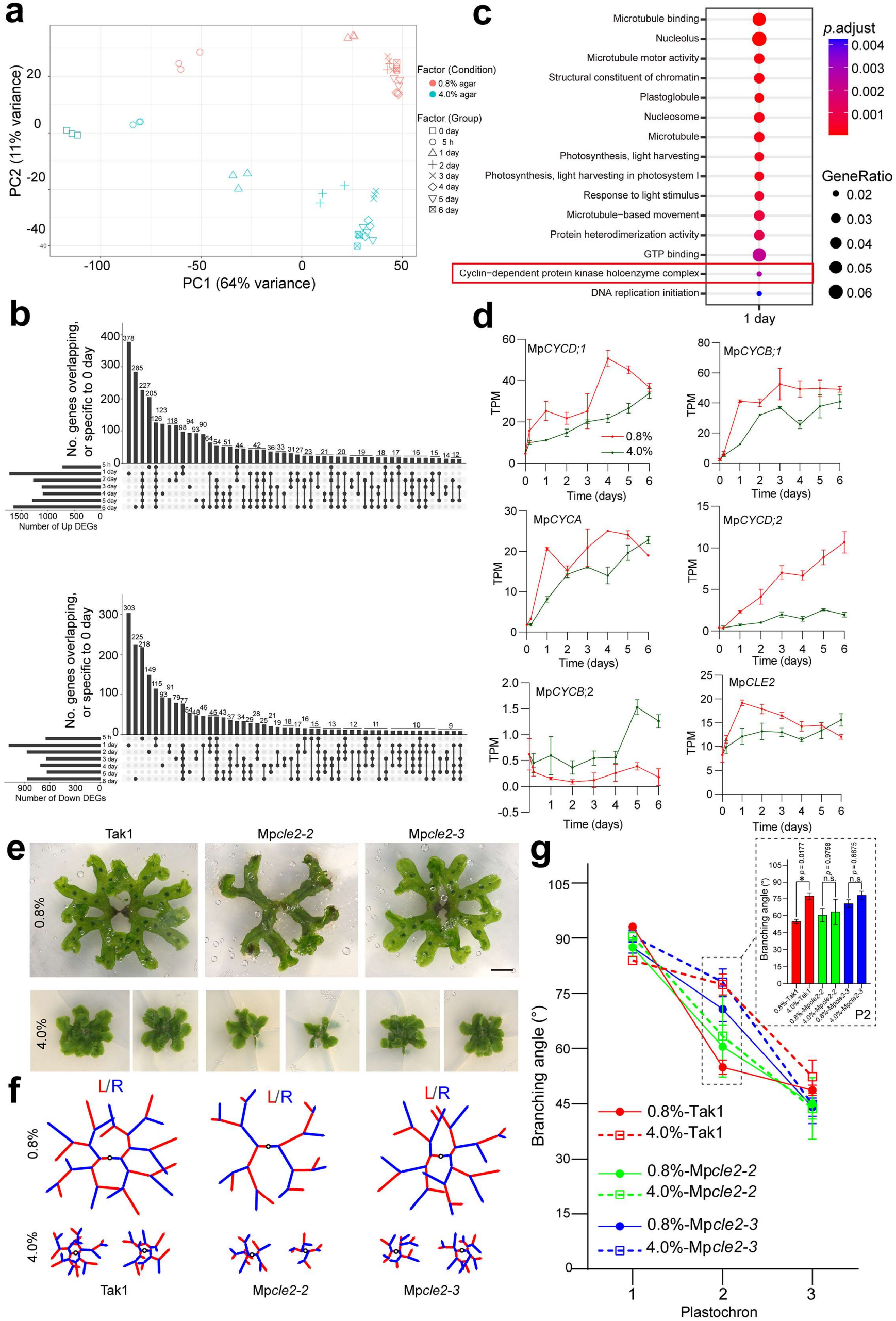
Mp*CLE2* mediates the stiffness-dependent regulation of branching angle. **a–d,** The expression levels of core cell cycle genes and cell proliferation genes in *Marchantia* are reduced on stiff substrates. **a**, Principal-component analysis (PCA) of the RNA sequencing (RNA-seq) results from gemmae growth on 0.8% and 4.0% agar media at different developmental time points. 0 day: gemma collected from gemma cups, 5 h: gemmae cultured on growth medium for 5 hours after removal from gemma cups, 1 day to 6 days: gemmae cultured on growth medium for 1 to 6 days after sowing. **b**, UpSet plot showing the numbers of common and unique genes that were up- or down-regulated in response to growth on stiff substrate. Dark circles indicate gene sets included in each intersection. **c**, Gene Ontology (GO) terms of the unique genes that were down-regulated by stiff substrates on the first day. **d**, Expression profiles of representative cell cycle genes and cell division genes during the time course of gemma development determined by RNA-seq. TPM: transcripts per million. Values are means ± SD (n = 3). **e,** Wild-type Tak1 and Mp*cle* mutants grown on media with different agar concentrations of 0.8% and 4.0%. Scale bar: 1 cm. Red: left-turning branches (L); blue, right-turning branches (R). **f,** Binary tree structure of thallus grown under different conditions. **g,** The quantifications of branching angle of thallus under different conditions. Gemmae of Tak1, Mp*cle2-2*, Mp*cle2-3*, were transferred from gemma cup onto the growth medium for 37 days. Values are means ± SEM (*N* ≥ 3 thalli) (One-way AVONA, \**p* < 0.05; n.s., not significant), n ≥ 6 (P1), n ≥ 12 (P2), n ≥ 24 (P3).

### Mp*CLE2* is required for the mechanosensitive changes in branching angle

Our RNA-seq data also identified a transcriptional repression of *CLAVATA3/EMBRYO SURROUNDING REGION-related2* (Mp*CLE2*) by increased substrate stiffness (Figure 4d). Mp*CLE2*, a homolog of *Arabidopsis CLAVATA3* (*AtCLV3*), regulates stem cell activity in the apical notch (Hirakawa et al., 2020). Compared with wild-type (WT) Tak-1 plants, Mp*cle2* mutants on 0.8% agar medium exhibited different tendencies of branching angles at P2, with Mp*cle2-2* more closely resembling WT grown on 0.8% agar while Mp*cle2-3* closer to 4.0% agar-grown WT (Figures 4e-4g). Despite similar growth reduction on stiff medium, both Mp*cle2-2* and Mp*cle2-3* branching angles appeared insensitive to substrate stiffness with P2 angle displaying no significant alterations (p = 0.98 and p = 0.69, respectively) (Figures 4e-4g). This indicated that stiffness-induced branching angle alteration depends on Mp*CLE2* function. Collectively, these results suggest that Mp*CLE2* contributes to full-plant morphology not only by the developmental regulation of thallus expansion and branching but also thallus response to substrate mechanics.

### Substrate stiffness modulates the spatiotemporal dynamics of cell proliferation and elongation

We next questioned how branching is achieved in a superficially disk-shaped gemma to the characteristic lobed thallus. Time-lapse imaging captured the stereotypical sequence of *Marchantia* thallus shape transitions (Figure 5a): two apical notches were initially separated by a small tongue-shaped tissue located at the distal end, opposite the stalk attachment point that originally connected with the mother plant. As development proceeded, four gemma lobes that flanked the apical notches expanded divergently accompanied by lateral expansion of the whole thallus, while the tongue region and the stalk attachment region invaginated. Such shape transitions of lobe expansion and tongue invagination also iterated during the subsequent P2 bifurcation at the tip of each branch (Figure 5a).

**Figure 5.**
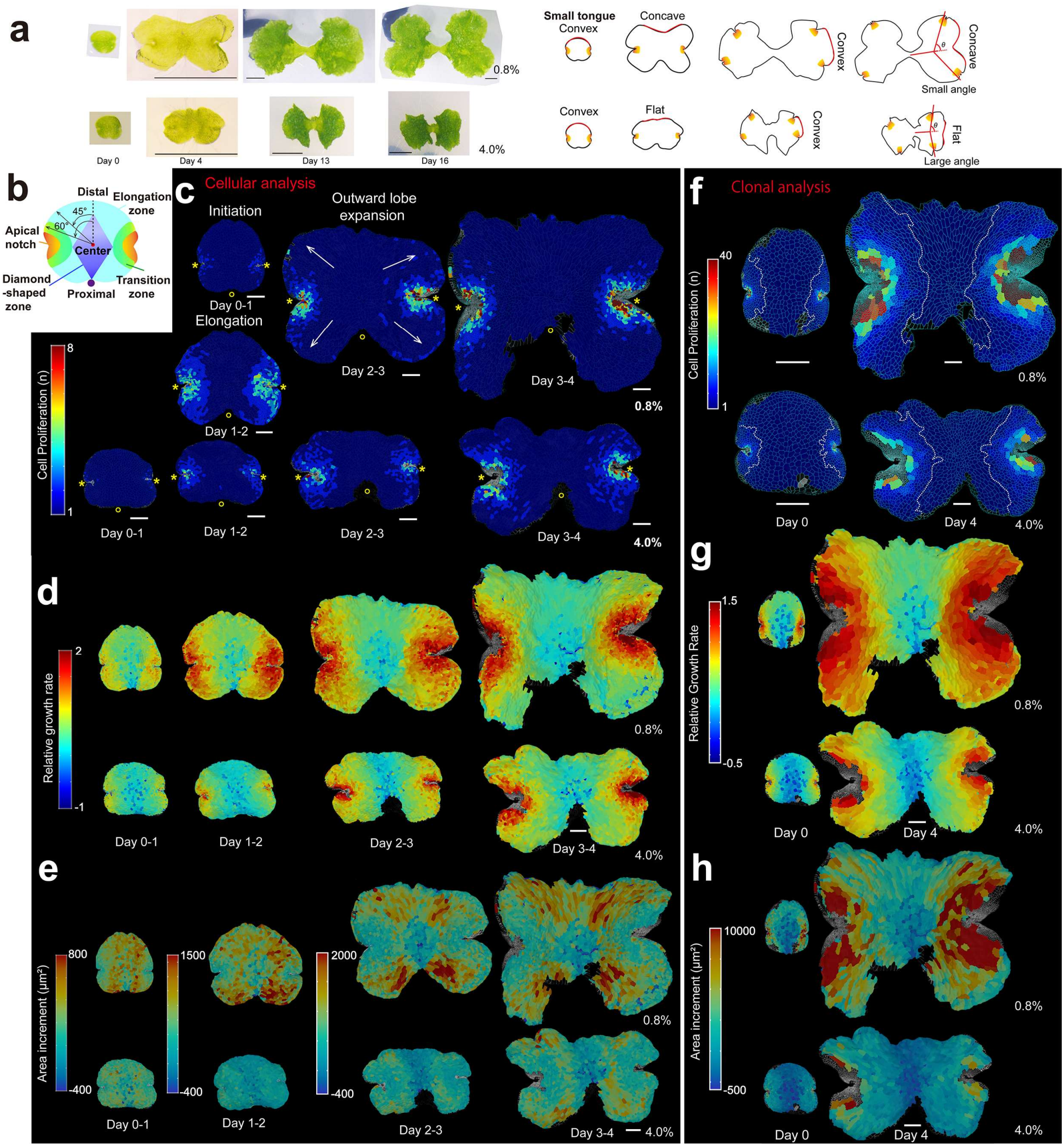
Substrate stiffness alters *Marchantia* gemma development through spatially heterogeneous cellular growth. **a,** Shape transformations in *Marchantia* thallus development. Images of gemma at P1 and P2 stages at different developmental time points on 0.8% and 4.0% agar media (left). Schematics illustrate the major developmental shape changes during P1-to-P2 transitions (right). Orange patches are apical notches; the red line indicates a small tongue-shaped protruding tissue. *θ*, branching angle. Scale bars, 1 mm. **b,** Thallus zonation based on different cellular activities. The angles indicate the cell position in the thallus, with the distal end of the tongue-shaped protrusion at 0°, apical notches at 90°, and the stalk attachment site at the proximal end at 180°. **c–e**, Heterogeneity of cellular growth in gemmae and the differences between conditions. The gemmae collected from gemma cups were grown on 0.8% and 4.0% agar media and confocal imaged at daily intervals from 0 to 4 DAS. Representative heatmaps of the number of cell divisions per day (**c**), cell areal relative growth rate (**d**) and cell areal increment (**e**). Heat maps are shown on the later mesh of two consecutive days. Yellow asterisks indicate apical notches; yellow empty circles mark the stalk attachment sites. **f–h**, Cellular lineage tracing of clonal sectors in gemma grown on different agar media by confocal tracking. Gemmae collected from gemma cups were grown on 0.8% and 4.0% agar media and confocal imaged at daily intervals. Representative lineage heatmaps between conditions, visualized on 0 DAS and their corresponding clonal sectors on 4 DAS. The local cell division number over 4 days (**f**), areal relative growth rate per day (**g**), cell areal increment over 4 days (**h**). All images shown are 3D surface projections extracted from 3D confocal *z* stacks of transgenic *Marchantia* expressing the plasma membrane marker *myr-mScarlet*. Scale bars, 200 μm (**c**–**h**).

Tissue growth is controlled by the combination of two processes, cell proliferation and cell expansion (Figure S8a). Given the repression of cell division-associated genes in gemmae grown on stiff medium, we then examined the coordinated cellular dynamics during thallus shape transition by 3D time-lapse confocal microscopy imaging (Figure S9a). On both soft and stiff media, cell proliferation and expansion progressively increased over the first four days of growth (Figure 5c-5e). Based on the complementary patterns of cell proliferation, cell expansion, and growth arrest, we divided the gemma into four functional regions: the apical notch defined by its concave geometry and high proliferation rate, the elongation zone defined by the long cell geometry and high absolute cell size increment, the transition zone located between the apical notch and the elongation zone with intermediate rates of proliferation and relative growth, and the diamond-shaped growth arrest zone at gemma center (Figure 5b). Interestingly, gemmae grown on different substrates shared similar growth patterns with distinct zone-specific cell sizes and growth patterns emerged on germination, where cell size, proliferation, cell area increment, and cell relative growth rate all formed a gradient from the apical notches to the thallus center (Figures 5c-5e, Figure S9b). This supported that an apical notch-originated positional cue (Marron, 2026) may coordinate local cellular growth in *Marchantia* thallus.

We next quantified cell proliferation and expansion based on the cell position with the following reference: the distal end of the tongue was designated as 0°, the apical notches as 90°, and the stalk attachment site as 180° (Figure S10). Consistent with the heat maps, we found that thalli grown on stiff medium exhibited reduced cell proliferation and expansion rates compared to those on soft medium, with the strongest difference between 1 and 2 DAS (Figures S11a-S11c). Interestingly, while proliferation and cell relative growth rate showed an apical notch-centric pattern (Figure S11a-S11c), the areal increment curves were M-shaped, with the highest level at around 45° and 135° that correspond to the elongation zones in the extending thallus lobes, a moderate level at the apical notches at 90° and the distal end at 0°, and lowest level at the proximal ends of the thallus at 180°, respectively (Figure S11d).

To examine the combined effect of both cell proliferation and expansion, we also quantified the cumulative growth in cell clonal sectors from 0 to 4 DAS (Figures 5f-5h, S8a, S9c). Both proliferation and relative growth rate of clonal sectors resembled an integration of daily cellular behaviors (Figures 5f, 5g) and their combined effect contributed to more cumulative tissue area increase at the apical notch and transition zone (Figures 5h, S9d). Between the two conditions, the spatial distributions of proliferation, growth rate and areal increment differed markedly, with all processes restricted primarily to apical notch regions on stiff substrates but more broadly distributed into the transition and elongation zone on soft media (Figures 5f-5h, Figures S11e-S11g). The general reduction and redistribution of tissue areal increment from lobe-enriched to apical-notch-enriched pattern likely resulted in the reduced lobe expansion and a global growth retardation on stiff substrate.

### Substrate stiffness reorients thallus growth field

The concave morphology of the apical notch suggests that growth should be locally reduced to generate invagination, however our measurements surprisingly showed that growth rate was higher at the apical notches (Figures 5g, S11f), which should lead to a convex, protruding growth. This indicates that growth magnitude alone cannot fully explain the observed tissue shape. We reasoned that growth orientation may modulate the effect of areal expansion in thallus geometry (Figure S8b) and found that, on soft medium, the principal orientations of cell expansion in the apical notch were predominantly circumferential and parallel to the concave tissue boundary, whereas the principal growth directions in the lobe-shaped flank regions was largely radial and normal to the convex tissue boundary (Figure 6a, 6c). Despite tissue-level difference, cellular growth orientation transitioned smoothly across zones, indicating a continuous co-alignment of growth orientation on cell level (Figure 6a, 6c). In other words, elongating cells in *Marchantia* thallus formed a tissue-level nematic field of growth, and where discrepancy between cell-level and tissue-level orientations could not resolve, –1/2 topological defects formed (Figure 6b, 6d). Topological defects are singularities in an ordered director field, around which the field direction is disordered and cannot be resolved locally (Figure S8c). As gemma developed, principal growth direction at the apical notch progressively deviated from the initial radial orientation, coinciding with the onset of lobe divergence (Figures 6a-6d). These results suggest that cellular growth reorientation may cause the emergence of topological defects, and together they contributed to lobe protrusion.

**Figure 6.**
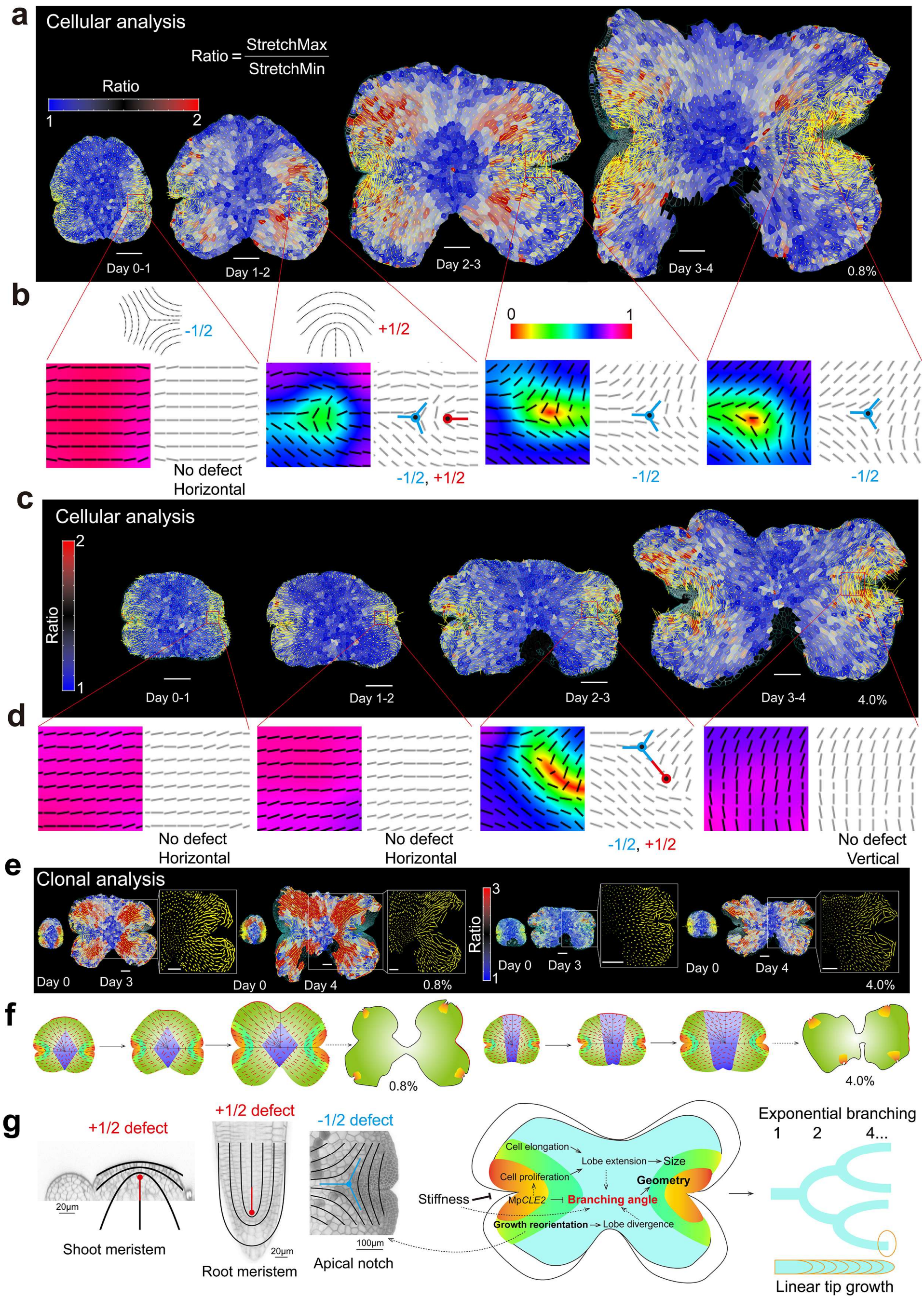
Substrate stiffness reorients cellular growth directions in *Marchantia* gemmae. **a-d**, Representative heatmaps of cellular growth anisotropy per day and topological defects localized at the apical notch regions during gemma development. Gemmae collected from gemma cups were grown on 0.8% (**a**) and 4.0% (**c**) agar media and confocal imaged at daily intervals. Yellow lines overlaid on the anisotropy heatmaps indicate the maximal principal direction of cell growth, line length proportional to the growth rate in this direction. Heatmaps are shown at the later time point of each pair of successive days. Color indicates ratio of expansion rate between maximal and minimal growth axes. The zoomed maps depict the cell growth field orientations (**b**, **d**) extracted from the image in (**a**, **c**) (black lines) and the local order coherency (color shading). The topological defects show −1/2 defect and +1/2 defect between 1 and 2 DAS, −1/2 defect on 2-3 DAS and 3-4 DAS on 0.8% agar. The schematics in the top left corner in (**b**) illustrate the orientation pattern around the defects. **e**, Representative heatmaps of clonal sector growth anisotropy traced from 0 to 3 DAS or 0 to 4 DAS, visualized on 0 DAS and 3 DAS or 4 DAS. Yellow lines overlaid on the anisotropy heatmaps indicate the maximal principal direction of growth. Color indicates ratio of expansion rate between maximal and minimal growth axes. **f**, Schematic illustrations of growth field reorientation during gemma development on substrates of different stiffness. **g,** Schematic illustrations of the mechanistic basis underlying *Marchantia* growth and branching patterns through multiscale coordination of cellular and tissular behaviors. (Left) The different classes of topological defects may direct the emergence and evolution of distinct growth strategies in meristematic tissues with convex or concave geometry. (Right) Substrate mechanics modulates plant branching angles through MpCLE2 activity and coordinated cell proliferation and expansion, which collectively determine the final thallus geometry. Exponential branching and linear tip growth together contribute to transitions between distinct growth modes. Scale bars, 200 μm (**a**, **c**, **e**).

Comparing corresponding positions in thalli between both media conditions, we found that cellular growth rate exhibited similar positional patterns with a uniform, proportional reduction on the stiff medium (Figure S11h). If growth orientations remain unchanged, proportional scaling of growth rates should only delay the progression of diverging thallus growth instead of generating a new, elongated thallus geometry on stiff medium (Figure S8b). We next determined cell extension direction, or stretch angle, and its deviation from the radial cell position in the thallus annotated as Δ angle, and found that after 1 DAS, principal growth orientations in soft-grown thalli started to focalize towards the tip of the expanding lobes but were still converged towards apical notches on stiff medium (Figure 6a, 6c, S12a-11c). This coincided with the prolonged horizontal thallus expansion in the directions of apical notches, and the delayed and unstable emergence of topological defect in stiff-grown thalli (Figure 6b, 6d). Analysis on clonal sectors, which represented an integration of daily growth reorientations, further confirmed that a rapid but less anisotropic growth near the apical notch and a not-so-fast but highly anisotropic growth in the elongation zone collectively generated the lobe protrusions on soft substrate (Figure 6e, S12d). Conversely, clonal sector growth on stiff medium was systematically biased towards the transverse axis, thereby promoting thallus widening and increasing the aspect ratio of thallus convex hull during early development (Figures 6e, S12d).

Interestingly, the growth field dynamics may predict future morphological outcomes. The stable – 1/2 topological defect, which located slightly behind the apical notch in soft substrate-grown thallus, conjoined three distinct growth orientations to maintain the simultaneous horizontal widening of the thallus and the diagonal lobe protrusions (Figure 6b, 6d). The amplifying effect of directional growths may lead to the “pinching” of slow-growing regions interlacing the protruding tissues, which may form tissue invaginations between iterative branching events (Figure 6f). On stiff medium, the transient emergence and annihilation of topological defects between 2 and 4 DAS were associated with an abrupt growth field reorientation near the apical notch (Figure 6b, 6d). This marked a two-step dynamic of horizontal-to-vertical growth switch with halted thallus widening followed by maximized lobe divergence, which may lead to a smaller thallus with wider angle between protruding lobes and, subsequently, thallus branches (Figure 6f). Together, these results suggest that both growth orientation and anisotropy are mechanosensitive parameters that determine *Marchantia* thallus shape transitions, and that substrate stiffness can reprogram anisotropic cellular growth to reshape thallus geometry.

## Discussion

In this study, we have analyzed and integrated several geometrical–topological processes and their interactions across multiple scales in the development of tree-like branched morphology of the *Marchantia* thallus. On cellular level, cell proliferation and elongation contribute to oriented tissue expansion; local coordination of oriented growth generates growth fields; conflict in subregions of growth fields creates tissue-level topological defects; topological defects amplify tissue growth divergence, leading to organ-level lobe outgrowth and subsequent branching; iterative branch initiation, divergence, elongation, and the “pinching” effect of slow-growing regions collectively generate the highly branched thallus morphology and its multimodal growth dynamics over time (Figure 6g). Although the underlying mechanism of apical notch separation still needs further investigation, the dynamics of topological defects in tissue growth fields can be regarded as sensitive indicators of branching initiation in response to mechanical cues, offering a useful framework for future studies of branch angle regulation. Interestingly, the strong morphological effect of substrate stiffness was attributed to cell proliferation and elongation during early gemma development, the most basic process in the multiscale system. And the suppression of Mp*CLE2*, an early-responsive gene in cell proliferation signaling (Hirakawa et al., 2020), is sufficient to suspend the branching response to substrate stiffness. This suggests that early cellular responses to environmental cues may have propagative, long-lasting effects on *Marchantia* gemma development.

Plants are continuously exposed to a wide range of environmental challenges, and they have evolved to respond and acclimate to these stimuli through dynamically adjusting their structure and architecture. As its namesake, *M. polymorpha* is known for its morphological plasticity, and our thigmomorphogenic study revealed different strategies besides the usual shorter-and-wider growth in other plant systems (Monshausen and Gilroy, 2009; Bengough et al., 2011; Wu et al., 2020; Pandey et al., 2021; Zhang et al., 2026). Branching angle responds specifically to substrate stiffness, while branch length appears to be co-regulated by substrate water availability. Branch timing is independent of substrate stiffness, which might represent an intrinsic developmental characteristic. And apical dominance, which is a form of branching asymmetry, was demonstrated to respond to different light qualities (Streubel et al., 2023). These suggest that *Marchantia* branching parameters may response to environmental stimuli in a highly modular manner, which provides a great opportunity for mechanistic studies of complex morphological design principles.

Our cellular analysis dissected the previously described tissue-level growth rate heterogeneity (Solly et al., 2017; Muller et al., 2026) into cell division and expansion, and added the missing aspects of growth orientation and anisotropy that further enriched the local dynamics of growing *Marchantia* thallus. Based on different cellular activities, we propose a tissue zonation system that divides the young *Marchantia* gemma into four functional zones partially analogous to *Arabidopsis* root (Figures 5b, 6f, 6g). Compared with the well-defined *Arabidopsis* zonation based on cell division cessation and elongation onset, cellular progression along *Marchantia* zones appears more gradual, with broad transition zones of both dividing and expanding cells occupying the inner half of the expanding lobes, and the elongation zone with rare division events occupying the outer half of the lobes. Moreover, whereas *Arabidopsis* root zones are stacked along the growth axis with unidirectional divisions and elongations in separate zones, like a segmented rocket booster system, the *Marchantia* thallus zones are orthogonal to the growth axis and all contribute to the anisotropic expansion of the growing lobes with different zone-specific weightage of proliferation, expansion, and growth anisotropy that coordinately alter its final morphology (Figure 6g). Such coordination corroborates the existence of tissue-level positional cues (Marron, 2026), and our genetic analysis revealed the involvement of the small peptide MpCLE2 (Hirakawa et al., 2020) in growth synchronization. Additionally, auxin signaling (Kato et al., 2020; Suzuki et al., 2023; Melissa et al., 2025; Bonter et al., 2026; Wallner et al., 2026), receptor activity (Komatsu et al., 2023) and tissue biomechanical properties (Bonfanti et al., 2023; Muller et al., 2026) are all likely candidates. Microtubule is a particularly interesting target, as it has been demonstrated to coordinate cell division orientation, growth anisotropy, and biomechanical feedback in various plant models including *Marchantia* thallus (Hamant et al., 2019; Bonfanti et al., 2023). Our RNA-seq analysis revealed several microtubule-related modules in substrate stiffness responses, and it would be exciting to examine their effects in the morphogenesis of thallus branches.

Interestingly, we found the emergence of –1/2 topological defects slightly behind the apical notches preceding lobe divergence, with the growth field locally periclinal to the concave meristem outline (Figure 6g). Topological defects have been studied in animal cell migration, tissue geometry, and biomechanical landscape (Saw et al., 2017; Maroudas-Sacks et al., 2021; Guillamat et al., 2022; Guillamat et al., 2026), but such concept was rarely discussed in-dept in plant development (Kramer, 1999). Inspired by our finding in the *Marchantia* meristem, we re-examined the root and shoot apical meristems of *Arabidopsis*, both having convex organ outlines (Figure 6g). Early works by Hejnowicz and colleagues proposed a natural coordinate system periclinal to the layered structure of root apical meristems and, although not explicitly specified, the proposed growth field implied a singularity equivalent of a +1/2 topological defect in longitudinal section, right above the stem cell niche (Hejnowicz, 1984; Hejnowicz and Karczewski, 1993; Nakielski and Lipowczan, 2012) (Figure 6g, S8c). Similarly in the shoot apical meristem, the strict in-plane division and growth of L1 and L2 cells and the general rootward growth of L3 cells also imply a +1/2 topological defect right below the stem cell niche (Figure 6g). These apparent associations of half-integer topological defects with both convex and concave meristems suggest that local conflict of 2D growth field orientations is a common feature in growing plant apices, and their signs may dictate organ growth trajectories. Indeed, half-integer topological defects have been associated with animal cell migration or growth-induced biomechanical conflicts in cell death (Saw et al., 2017), tissue branching (Maroudas-Sacks et al., 2021), cell monolayer folding (Guillamat et al., 2026), and have been proposed as “organizing centers” of animal morphogenesis (Maroudas-Sacks et al., 2021). The apparent association of topological defects near plant stem cell regions may also support an “organizer” function (Figure 6g). With no cell migration to resolve these defects, growth field topology in plants may have even stronger impacts in growth and developmental plasticity.

## Acknowledgements

We thank Daisuke Urano, Takayuki Kohchi, Sarah Robinson and Yuki Hirakawa for sharing the plant materials. We thank Christophe Godin, Yuki Hirakawa and Ikram Blilou for critical reading of this manuscript. We acknowledge Yan Tong and Yangchen Lin at the Light Microscopy Facility at Center for Bioimaging Science (LM CBIS, Department of Biological Sciences), National University of Singapore for scientific and technical assistance. This work was supported by an MOE AcRF Tier 2 grant (MOE-000394-00), a Tier 1 grant (21-0065-A0001), an NUS PYP Start-Up grant (MechaPlant) to Y.L., and a National Research Foundation, Singapore, Mid-sized grant (NRF-MSG-2023-0001) to J.L.Y. X.Z was further supported by an MOE Tier 1 grant (26-0735-A0001) and an NUS LHK fund to Y.L. This work is a tribute to the late Arezki Boudaoud.

## Author contributions

Y.L. and X.Z. conceptualized the project and wrote the paper. Y.L supervised the data collection and analysis. X.Z. performed majority of the experiments and data analysis. X.Y.L. and F.Y. assisted in the bench experiments related to plant culturing, imaging and data analysis. A.R.S. and J.L.Y. performed the nanoindentation experiments.

## Data availability

The data that support the findings of this study are available from the corresponding author upon reasonable request.

## Methods

### Plant materials and growth conditions

All wild-type plants used in this study were the *M. polymorpha* male line Takaragaike-1 (Ishizaki et al., 2008). The transgenic line used in this study was described previously: the reporter line containing Mp*EF1a::myr-mScarlet* (Bonfanti et al., 2023) and mutants Mp*cle2-2*, Mp*cle2-3* (Hirakawa et al., 2020). The gemmae were germinated and grown on half strength Gamborg’s B5 solid medium containing 0.8% agar as normal condition, and with 0.5% agar, 1.5% agar, 2.5% agar and 4.0% agar for substrate stiffness tests. For growth analysis, gemmae were plated on Petri dishes and grown at 22 °C under long-day condition (16 hr light and 8 hr dark) with white light intensity of 80 mmol/m^2^/s. The time point at which gemmae were transferred from the gemma cup onto the growth medium was defined as 0 DAS.

### Thallus growth analysis

Macroscopic images of *Marchantia* thalli were taken from 6 DAS on the growth medium using a Nikon D3000 digital camera with a Nikkor AF-S DX 18-55mm f/3.5-5.6G lens in time intervals of 24 hr. The images were analyzed using Fiji (Schindelin et al., 2012) for calculation of projected area, convex area and thallus expansion along its longitudinal axis. To measure tissue overlaps, thalli were photographed on growth medium then dissected to capture the total thallus area without overlaps. Overlapped areas were calculated by subtracting total thallus area with projected area. To quantify thallus architecture, a skeleton was manually generated in Fiji by drawing a line along the longitudinal axis through the center of each branch of the thallus. The coordinates of the start and end points of each line segment were extracted using a custom script and exported to Excel for subsequent quantitative analysis, including branch length in each plastochron, branching angle, the distance from each branch tip to the center of plant, tip angle. Left and right branches were manually determined based on their positions, and branching angles were assigned as positive for all branches in the corresponding directions. In rare cases, both left and right branches were found on the same side of the parent axis, and the branch in the wrong side was assigned with negative branching angle. The origin-to-tip angle was calculated from consecutive branching angles by vector addition, with signs indicating direction. Values can exceed beyond -180°∼180° when branch tips rotate around thallus center.

### Nanoindentation

The stiffness of the agar substrate was determined as previously reported (Sun et al., 2025). Solid agar media were casted in Petri dishes, hydrated with 1× PBS, and indented with an Optics11Life Chiaro Nanoindenter with spherical probes to determine the Young’s modulus (tip radius = 49.5 μm; for 2.5% and 4% agar, *k* = 47.9 N m^−1^; for the other groups, *k* = 0.46 N m^−1^). Calibration was performed against a glass dish of the same kind. Dynamical mechanical analysis (DMA) was set up as a matrix scan with a step size of 800 μm. During DMA scanning, the sample was rapidly indented to the maximum indentation depth (3 μm) in 0.1s and held for 20 s to allow full relaxation. An oscillatory frequency sweep was subsequently performed at of 1, 2, 4 and 10 Hz with 300 nm amplitude. Five oscillation periods were recorded for all frequencies, except for the 10 Hz measurements, where ten periods were used ensure a minimum oscillation time of 1 s. The Young’s modulus was calculated by fitting the initial loading curve to the Hertzian contact model with Poisson’s ratio ν = 0.5 in the Optics11 DataViewer software (v.2.7.0). The storage modulus (*E*’) and loss modulus (*E*’’) were determined along the DMA frequency sweeps using the Optics11 DataViewer software (v.2.7.0).

### RNA sequencing analysis

Gemmae were collected from gemma cups and transferred to growth media containing 0.8% and 4.0% agar. Samples were collected from gemma cup or at 5h, 1 day, 2 days, 3 days, 4 days, 5 days, and 6 days after sowing. Total RNA was extracted using a RNeasy Plant Mini Kit (Qiagen). Three biological replicates were used for RNA-seq. RNA purity, integrity and quantitation were assessed using an Agilent 5400 (Agilent Technologies). RNA sequencing was performed by Novogene Co., Ltd. and data analysis was performed by MyGen Informatics. Low-quality bases were trimmed and adapter sequences were removed from the raw sequencing data using Fastp (Chen et al., 2018). The clean reads were then mapped to *M. polymorpha* Tak-1 genome (v7.1) using HISAT2 (Kim et al., 2019). Read numbers mapped to each gene were calculated using FeatureCounts (Liao et al., 2014). Differential expressed genes were identified using DESeq2 (Love et al., 2014). The data were subsequently analyzed in R, and plots were generated using custom scripts.

### L-system-based thallus branching model

We implemented a parametric L-system framework (Lindenmayer, 1975; Boudon et al., 2012; Prusinkiewicz and Lindenmayer, 2012) to simulate the development of branching architecture in the *M. polymorpha* thallus. The model represents thallus architecture using bracketed L-strings, in which square brackets denoted daughter branches generated from an active apical meristem. The basic branching rule was defined as

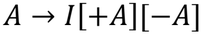

Where *A* represents an active apex and *I* represents a newly generated internodal segment. Thus, each active apex produces a new axial segment followed by two daughter apices with the same branching angle but in opposite directions + and –, resulting in recursive dichotomous branching. To incorporate developmental progression, each apex was indexed by developmental order *n*, and the corresponding internode length was assigned according to *n*. Three types of growth were simulated: progressive elongation, in which internode length increased by 0.4 model units at each successive derivation step; progressive shortening, in which internode length decreased by 0.4 model units at each successive derivation step; and constant elongation, in which internode length was maintained at the same model units throughout the derivation. The two daughter branches were oriented symmetrically relative to the parental axis, with rotation angles, respectively. The branch radius was maintained at 0.2 model units. The L-system was iteratively expanded from the initial axiom *A*(0) according to the production rule. At each derivation step, newly generated internodal segments were assigned geometric parameters according to their developmental order. The resulting L-string was then visualized using the codes by (Godin and Boudon, 2025) and interpreted geometrically in Fiji to generate the simulated thallus architecture, allowing branch length and branching geometry to be quantified from the simulated structures.

### Confocal microscopy and image analysis

All fluorescent images were acquired using a Leica Stellaris 8 Confocal microscope equipped with a water-immersion objective (HC APO L 20×/1.00 WATER). Fluorescence excitation was performed using laser with 552 nm and emission was collected at 584-610 nm. The image stacks were acquired at 1024×1024 or 512×512 pixels, with a 1-µm step size in the Z-dimension. The fluorescent images were collected at 24-h intervals and analyzed using MorphoGraphX software as previously described (Vlad et al., 2014). When samples were larger than the scanning field of view, multiple overlapping image stacks were collected and subsequently stitched together using MorphoGraphX (Barbier de Reuille et al., 2015; Strauss et al., 2022). Following manual cell segmentation on the reconstructed 3D tissue surface, parent-daughter cell relationships between successive days were manually identified and further verified using the “Check correspondence” function in MorphoGraphX. Cell surface area, cell proliferation and growth anisotropy were quantified using MorphoGraphX. To calculate cell growth, the surface area of each mother cell at a given time point was compared with the combined surface area of its daughter cells at the subsequent time point. The cellular growth rate and area increment were defined as:

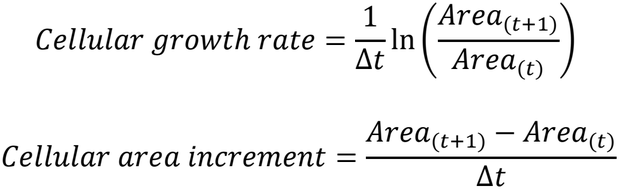

To compare cellular growth at corresponding angular positions, all images were rotationally aligned using the two apical notches as reference landmarks (Figure S10). The line connecting the two apical notches was set horizontally, thereby standardizing the orientation of all gemmae, with the side connecting to the stalk facing downward and the opposite side facing upward. This standardized orientation was subsequently used for quantitative analyses of cellular proliferation, cellular growth rate, cellular area increment, cellular growth orientation and stretch angle. Heat-maps for area growth rate, area increment, proliferation and anisotropy between two time-points are displayed on the later time-point.

To reconstruct cell lineages and quantify cell growth over distinct time points, Excel-based calculations were used to establish parent-daughter cellular relationships between different time points, with manual corrections performed when required. A custom Python script was subsequently used to calculate cellular growth based on the reconstructed lineage relationships at the corresponding time points (Le Gloanec et al., 2024), thereby enabling the quantification of cell growth over extended time points. Cell proliferation was quantified by counting the number of daughter cells derived from each mother cell at the preceding time point. The heat-maps of cell growth were visualized at both the early and later time points.

For growth field analysis, the StrainMax maps that displayed the principal growth orientations were exported from MorphoGraphX and analyzed in Fiji by using the plugin OrientationJ (Püspöki et al., 2016). All StrainMax maps were scaled by the thallus width to 982 pixels with each strain segment set to 11 pixels long, and orientational vector fields were retrieved using Riesz Filters gradient with *σ* = 15 pixels and vector grid size 10 pixels. Local coherency of the orientational vector field was computed using Riesz Filters gradient with *σ* = 15 pixels, and local minimum was identified as topological defect. Defect charges were assigned manually.

## Reference

Abitbol-Spangaro, J., Cloarec, G., Muller, A., Hallet, S., Boulogne, C., Gillet, C., Schmidt, V., Dobrev, P.I., Skokan, R., Couvreur, V., de Keijzer, J., Godin, C., and Coudert, Y. (2025). Robust branch patterning in moss shoots via symplasmic auxin diffusion. Current Biology 35, 5238–5251.e5210.

Barbier de Reuille, P., Routier-Kierzkowska, A.-L., Kierzkowski, D., Bassel, G.W., Schüpbach, T., Tauriello, G., Bajpai, N., Strauss, S., Weber, A., Kiss, A., Burian, A., Hofhuis, H., Sapala, A., Lipowczan, M., Heimlicher, M.B., Robinson, S., Bayer, E.M., Basler, K., Koumoutsakos, P., Roeder, A.H.K., Aegerter-Wilmsen, T., Nakayama, N., Tsiantis, M., Hay, A., Kwiatkowska, D., Xenarios, I., Kuhlemeier, C., and Smith, R.S. (2015). MorphoGraphX: A platform for quantifying morphogenesis in 4D. eLife 4, e05864.

Barthélémy, D., and Caraglio, Y. (2007). Plant Architecture: A Dynamic, Multilevel and Comprehensive Approach to Plant Form, Structure and Ontogeny. Annals of Botany 99, 375–407.

Bengough, A.G., McKenzie, B.M., Hallett, P.D., and Valentine, T.A. (2011). Root elongation, water stress, and mechanical impedance: a review of limiting stresses and beneficial root tip traits. Journal of Experimental Botany 62, 59–68.

Bonfanti, A., Smithers, E.T., Bourdon, M., Guyon, A., Carella, P., Carter, R., Wightman, R., Schornack, S., Jönsson, H., and Robinson, S. (2023). Stiffness transitions in new walls post-cell division differ between Marchantia polymorpha gemmae and Arabidopsis thaliana leaves. Proceedings of the National Academy of Sciences 120, e2302985120.

Bonter, I., Rebmann, M., Delmans, M., Romani, F., and Haseloff, J. (2026). Marchantia stem cell maintenance and re-establishment are controlled by MpPIN1-mediated auxin transport and ARF signalling. bioRxiv, 2026.2006.2029.735252.

Boudon, F., Pradal, C., Cokelaer, T., Prusinkiewicz, P., and Godin, C. (2012). L-Py: An L-System Simulation Framework for Modeling Plant Architecture Development Based on a Dynamic Language. Frontiers in Plant Science Volume 3–2012.

Bowman, J.L., Kohchi, T., Yamato, K.T., Jenkins, J., Shu, S., Ishizaki, K., Yamaoka, S., Nishihama, R., Nakamura, Y., Berger, F., Adam, C., Aki, S.S., Althoff, F., Araki, T., Arteaga-Vazquez, M.A., Balasubrmanian, S., Barry, K., Bauer, D., Boehm, C.R., Briginshaw, L., Caballero-Perez, J., Catarino, B., Chen, F., Chiyoda, S., Chovatia, M., Davies, K.M., Delmans, M., Demura, T., Dierschke, T., Dolan, L., Dorantes-Acosta, A.E., Eklund, D.M., Florent, S.N., Flores-Sandoval, E., Fujiyama, A., Fukuzawa, H., Galik, B., Grimanelli, D., Grimwood, J., Grossniklaus, U., Hamada, T., Haseloff, J., Hetherington, A.J., Higo, A., Hirakawa, Y., Hundley, H.N., Ikeda, Y., Inoue, K., Inoue, S.-i., Ishida, S., Jia, Q., Kakita, M., Kanazawa, T., Kawai, Y., Kawashima, T., Kennedy, M., Kinose, K., Kinoshita, T., Kohara, Y., Koide, E., Komatsu, K., Kopischke, S., Kubo, M., Kyozuka, J., Lagercrantz, U., Lin, S.-S., Lindquist, E., Lipzen, A.M., Lu, C.-W., De Luna, E., Martienssen, R.A., Minamino, N., Mizutani, M., Mizutani, M., Mochizuki, N., Monte, I., Mosher, R., Nagasaki, H., Nakagami, H., Naramoto, S., Nishitani, K., Ohtani, M., Okamoto, T., Okumura, M., Phillips, J., Pollak, B., Reinders, A., Rövekamp, M., Sano, R., Sawa, S., Schmid, M.W., Shirakawa, M., Solano, R., Spunde, A., Suetsugu, N., Sugano, S., Sugiyama, A., Sun, R., Suzuki, Y., Takenaka, M., Takezawa, D., Tomogane, H., Tsuzuki, M., Ueda, T., Umeda, M., Ward, J.M., Watanabe, Y., Yazaki, K., Yokoyama, R., Yoshitake, Y., Yotsui, I., Zachgo, S., and Schmutz, J. (2017). Insights into Land Plant Evolution Garnered from the <em>Marchantia polymorpha</em> Genome. Cell 171, 287–304.e215.

Chen, J., Yu, R., Li, N., Deng, Z., Zhang, X., Zhao, Y., Qu, C., Yuan, Y., Pan, Z., Zhou, Y., Li, K., Wang, J., Chen, Z., Wang, X., Wang, X., He, S.-N., Dong, J., Deng, X.W., and Chen, H. (2023). Amyloplast sedimentation repolarizes LAZYs to achieve gravity sensing in plants. Cell 186, 4788–4802.e4715.

Chen, S., Zhou, Y., Chen, Y., and Gu, J. (2018). fastp: an ultra-fast all-in-one FASTQ preprocessor. Bioinformatics 34, i884–i890.

Conn, A., Pedmale, U.V., Chory, J., and Navlakha, S. (2017). High-Resolution Laser Scanning Reveals Plant Architectures that Reflect Universal Network Design Principles. Cell Systems 5, 53–62.e53.

Dascenco, D., Erfurth, M.-L., Izadifar, A., Song, M., Sachse, S., Bortnick, R., Urwyler, O., Petrovic, M., Ayaz, D., He, H., Kise, Y., Thomas, F., Kidd, T., and Schmucker, D. (2015). Slit and Receptor Tyrosine Phosphatase 69D Confer Spatial Specificity to Axon Branching via Dscam1. Cell 162, 1140–1154.

Eloy, C., Fournier, M., Lacointe, A., and Moulia, B. (2017). Wind loads and competition for light sculpt trees into self-similar structures. Nature communications 8, 1014.

Enquist, B.J., Brown, J.H., and West, G.B. (1998). Allometric scaling of plant energetics and population density. Nature 395, 163–165.

Ferraro, P., Godin, C., and Prusinkiewicz, P. (2005). TOWARD A QUANTIFICATION OF SELF-SIMILARITY IN PLANTS. Fractals 13, 91–109.

Fleury, V., Gouyet, J.-F., and Léonetti, M. (2013). Branching in nature: dynamics and morphogenesis of branching structures, from cell to river networks. (Springer Science & Business Media).

Godin, C., and Sinoquet, H. (2005). Functional–structural plant modelling. New phytologist 166, 705–708.

Godin, C., and Ferraro, P. (2010). Quantifying the Degree of Self-Nestedness of Trees: Application to the Structural Analysis of Plants. IEEE/ACM Transactions on Computational Biology and Bioinformatics 7, 688–703.

Godin, C., and Boudon, F. (2025). Riemannian L-systems: modelling growing forms in curved spaces. Quantitative Plant Biology 6, e38.

Guillamat, P., Blanch-Mercader, C., Pernollet, G., Kruse, K., and Roux, A. (2022). Integer topological defects organize stresses driving tissue morphogenesis. Nature Materials 21, 588–597.

Guillamat, P., Mirza, W., Bal, P.K., Gómez-González, M., Roca-Cusachs, P., Arroyo, M., and Trepat, X. (2026). Guidance of cellular nematic elastomers into shape-programmable living surfaces. Science 392, 317–323.

Hamant, O. (2013). Widespread mechanosensing controls the structure behind the architecture in plants. Current Opinion in Plant Biology 16, 654–660.

Hamant, O., Inoue, D., Bouchez, D., Dumais, J., and Mjolsness, E. (2019). Are microtubules tension sensors? Nature Communications 10, 2360.

Hannezo, E., Scheele, C.L.G.J., Moad, M., Drogo, N., Heer, R., Sampogna, R.V., van Rheenen, J., and Simons, B.D. (2017). A Unifying Theory of Branching Morphogenesis. Cell 171, 242–255.e227.

Hejnowicz, Z. (1984). Trajectories of principal directions of growth, natural coordinate system in growing plant organ. Acta Societatis Botanicorum Poloniae 53, 29.

Hejnowicz, Z., and Karczewski, J. (1993). Modeling of meristematic growth of root apices in a natural coordinate system. American Journal of Botany 80, 309–315.

Hirakawa, Y. (2022). Evolution of meristem zonation by CLE gene duplication in land plants. Nature Plants 8, 735–740.

Hirakawa, Y., Fujimoto, T., Ishida, S., Uchida, N., Sawa, S., Kiyosue, T., Ishizaki, K., Nishihama, R., Kohchi, T., and Bowman, J.L. (2020). Induction of multichotomous branching by CLAVATA peptide in Marchantia polymorpha. Current Biology 30, 3833–3840. e3834.

Honda, H., and Fisher, J.B. (1978). Tree Branch Angle: Maximizing Effective Leaf Area. Science 199, 888–890.

Ishizaki, K., Chiyoda, S., Yamato, K.T., and Kohchi, T. (2008). Agrobacterium-Mediated Transformation of the Haploid Liverwort Marchantia polymorpha L., an Emerging Model for Plant Biology. Plant and Cell Physiology 49, 1084–1091.

Kareem, A., van Wüllen, A.K., Zhang, A., Walckiers, G., Fasth, E., and Melnyk, C.W. (2025). Water availability positions auxin response maxima to determine plant regeneration fates. Nature Plants 11, 1367–1379.

Kato, H., Mutte, S.K., Suzuki, H., Crespo, I., Das, S., Radoeva, T., Fontana, M., Yoshitake, Y., Hainiwa, E., van den Berg, W., Lindhoud, S., Ishizaki, K., Hohlbein, J., Borst, J.W., Boer, D.R., Nishihama, R., Kohchi, T., and Weijers, D. (2020). Design principles of a minimal auxin response system. Nature Plants 6, 473–482.

Kim, D., Paggi, J.M., Park, C., Bennett, C., and Salzberg, S.L. (2019). Graph-based genome alignment and genotyping with HISAT2 and HISAT-genotype. Nature Biotechnology 37, 907–915.

Komatsu, A., Kodama, K., Mizuno, Y., Fujibayashi, M., Naramoto, S., and Kyozuka, J. (2023). Control of vegetative reproduction in <em>Marchantia polymorpha</em> by the KAI2-ligand signaling pathway. Current Biology 33, 1196–1210.e1194.

Kramer, E.M. (1999). Observation of Topological Defects in the Xylem of Populus deltoides and Implications for the Vascular Cambium. Journal of Theoretical Biology 200, 223–230.

Le Gloanec, C., Gómez-Felipe, A., Alimchandani, V., Branchini, E., Bauer, A., Routier-Kierzkowska, A.-L., and Kierzkowski, D. (2024). Modulation of cell differentiation and growth underlies the shift from bud protection to light capture in cauline leaves. Plant Physiology 196, 1214–1230.

Li, J., Yao, X., Lai, H., Zhang, X., and Zhong, J. (2024). The diversification of the shoot branching system: A quantitative and comparative perspective in meristem determinacy. Current Opinion in Plant Biology 81, 102574.

Li, X., Xie, C., Cheng, L., Tong, H., Bock, R., Qian, Q., and Zhou, W. (2025). The next Green Revolution: integrating crop architectype and physiotype. Trends in Biotechnology 43, 2479–2493.

Liao, Y., Smyth, G.K., and Shi, W. (2014). featureCounts: an efficient general purpose program for assigning sequence reads to genomic features. Bioinformatics 30, 923–930.

Lindenmayer, A. (1971). Developmental systems without cellular interactions, their languages and grammars. Journal of Theoretical Biology 30, 455–484.

Lindenmayer, A. (1975). Developmental algorithms for multicellular organisms: A survey of L-systems. Journal of Theoretical Biology 54, 3–22.

Love, M.I., Huber, W., and Anders, S. (2014). Moderated estimation of fold change and dispersion for RNA-seq data with DESeq2. Genome Biology 15, 550.

Maroudas-Sacks, Y., Garion, L., Shani-Zerbib, L., Livshits, A., Braun, E., and Keren, K. (2021). Topological defects in the nematic order of actin fibres as organization centres of Hydra morphogenesis. Nature Physics 17, 251–259.

Marron, A.O. (2026). Laser ablation microscopy reveals apical notch, apical dominance, and meristem regeneration dynamics in Marchantia polymorpha. Proceedings of the National Academy of Sciences 123, e2600460123.

Melissa, D.Á., Luis, L.M.J., Eduardo, F.S., Annie, E.C., Domingo, M.Á., Jesús, L.R., Fernando, O.M., John, B.L., Mario, A.V.A., and Cruz-Ramírez, A. (2025). The mp ANT-auxin loop modulates Marchantia polymorpha development. Physiologia Plantarum 177, e70365.

Monshausen, G.B., and Gilroy, S. (2009). Feeling green: mechanosensing in plants. Trends in Cell Biology 19, 228–235.

Moulia, B., Coutand, C., and Lenne, C. (2006). Posture control and skeletal mechanical acclimation in terrestrial plants: implications for mechanical modeling of plant architecture. American Journal of Botany 93, 1477–1489.

Muller, E., Ropitaux, M., Durambur, G., Bovio, S., Laplaud, V., Gebhard, L., Lehner, A., Drevensek, S., and Boudaoud, A. (2026). Dual role of the receptor kinase FERONIA in regulating tissue mechanics and growth. Science Advances 12, eaeb8608.

Murray, C.D. (1927). A relationship between circumference and weight in trees and its bearing on branching angles. The Journal of general physiology 10, 725–729.

Nakielski, J., and Lipowczan, M. (2012). A method to determine the displacement velocity field in the apical region of the Arabidopsis root. Planta 236, 1547–1557.

Niklas, K.J. (2000). The Evolution of Plant Body Plans—A Biomechanical Perspective. Annals of Botany 85, 411–438.

Oyarte Galvez, L., Bisot, C., Bourrianne, P., Cargill, R., Klein, M., van Son, M., van Krugten, J., Caldas, V., Clerc, T., Lin, K.-K., Kahane, F., van Staalduine, S., Stewart, J.D., Terry, V., Turcu, B., van Otterdijk, S., Babu, A., Kamp, M., Seynen, M., Steenbeek, B., Zomerdijk, J., Tutucci, E., Sheldrake, M., Godin, C., Kokkoris, V., Stone, H.A., Kiers, E.T., and Shimizu, T.S. (2025). A travelling-wave strategy for plant–fungal trade. Nature 639, 172–180.

Palubicki, W., Horel, K., Longay, S., Runions, A., Lane, B., Měch, R., and Prusinkiewicz, P. (2009). Self-organizing tree models for image synthesis. ACM Trans. Graph. 28, Article 58.

Pandey, B.K., Huang, G., Bhosale, R., Hartman, S., Sturrock, C.J., Jose, L., Martin, O.C., Karady, M., Voesenek, L.A.C.J., Ljung, K., Lynch, J.P., Brown, K.M., Whalley, W.R., Mooney, S.J., Zhang, D., and Bennett, M.J. (2021). Plant roots sense soil compaction through restricted ethylene diffusion. Science 371, 276–280.

Petry, S., Groen, Aaron C., Ishihara, K., Mitchison, Timothy J., and Vale, Ronald D. (2013). Branching Microtubule Nucleation in <em>Xenopus</em> Egg Extracts Mediated by Augmin and TPX2. Cell 152, 768-777.

Pons, B.E. (2013). Generalized self-contacting symmetric fractal trees. Symmetry Cult Sci 21, 333–351.

Prusinkiewicz, P., and Barbier de Reuille, P. (2010). Constraints of space in plant development. Journal of Experimental Botany 61, 2117–2129.

Prusinkiewicz, P., and Lindenmayer, A. (2012). The algorithmic beauty of plants. (Springer Science & Business Media).

Püspöki, Z., Storath, M., Sage, D., and Unser, M. (2016). Transforms and Operators for Directional Bioimage Analysis: A Survey. In Focus on Bio-Image Informatics, W.H. De Vos, S. Munck, and J.-P. Timmermans, eds (Cham: Springer International Publishing), pp. 69–93.

Romani, F., Bonter, I., Rebmann, M., Takahashi, G., Guzman-Chavez, F., De Batté, F., Hirakawa, Y., and Haseloff, J. (2026). A simple cell-cycle control system in Marchantia polymorpha provides a framework for understanding plant cell proliferation. The Plant Cell 38.

Saw, T.B., Doostmohammadi, A., Nier, V., Kocgozlu, L., Thampi, S., Toyama, Y., Marcq, P., Lim, C.T., Yeomans, J.M., and Ladoux, B. (2017). Topological defects in epithelia govern cell death and extrusion. Nature 544, 212–216.

Schindelin, J., Arganda-Carreras, I., Frise, E., Kaynig, V., Longair, M., Pietzsch, T., Preibisch, S., Rueden, C., Saalfeld, S., Schmid, B., Tinevez, J.-Y., White, D.J., Hartenstein, V., Eliceiri, K., Tomancak, P., and Cardona, A. (2012). Fiji: an open-source platform for biological-image analysis. Nature Methods 9, 676–682.

Schütz, L.M., Louveaux, M., Vilches Barro, A., Bouziri, S., Cerrone, L., Wolny, A., Kreshuk, A., Hamprecht, F.A., and Maizel, A. (2021). Integration of Cell Growth and Asymmetric Division during Lateral Root Initiation in Arabidopsis thaliana. Plant and Cell Physiology 62, 1269–1279.

Shi, B., Zhang, C., Tian, C., Wang, J., Wang, Q., Xu, T., Xu, Y., Ohno, C., Sablowski, R., and Heisler, M.G. (2016). Two-step regulation of a meristematic cell population acting in shoot branching in Arabidopsis. PLoS Genetics 12, e1006168.

Shimamura, M. (2016). Marchantia polymorpha : Taxonomy, Phylogeny and Morphology of a Model System. Plant and Cell Physiology 57, 230–256.

Shinozaki, K., Yoda, K., Hozumi, K., and Kira, T. (1964). A quantitative analysis of plant form-the pipe model theory: II. Further evidence of the theory and its application in forest ecology. Japanese journal of ecology 14, 133–139.

Solly, J.E., Cunniffe, N.J., and Harrison, C.J. (2017). Regional Growth Rate Differences Specified by Apical Notch Activities Regulate Liverwort Thallus Shape. Current Biology 27, 16–26.

Strauss, S., Runions, A., Lane, B., Eschweiler, D., Bajpai, N., Trozzi, N., Routier-Kierzkowska, A.-L., Yoshida, S., Rodrigues da Silveira, S., Vijayan, A., Tofanelli, R., Majda, M., Echevin, E., Le Gloanec, C., Bertrand-Rakusova, H., Adibi, M., Schneitz, K., Bassel, G.W., Kierzkowski, D., Stegmaier, J., Tsiantis, M., and Smith, R.S. (2022). Using positional information to provide context for biological image analysis with MorphoGraphX 2.0. eLife 11, e72601.

Streubel, S., Deiber, S., Rötzer, J., Mosiolek, M., Jandrasits, K., and Dolan, L. (2023). Meristem dormancy in <em>Marchantia polymorpha</em> is regulated by a liverwort-specific miRNA and a clade III <em>SPL</em> gene. Current Biology 33, 660–674.e664.

Suzuki, H., Kato, H., Iwano, M., Nishihama, R., and Kohchi, T. (2023). Auxin signaling is essential for organogenesis but not for cell survival in the liverwort Marchantia polymorpha. Plant Cell 35, 1058–1075.

Vermeer, J.E.M., von Wangenheim, D., Barberon, M., Lee, Y., Stelzer, E.H.K., Maizel, A., and Geldner, N. (2014). A Spatial Accommodation by Neighboring Cells Is Required for Organ Initiation in Arabidopsis. Science 343, 178–183.

Vlad, D., Kierzkowski, D., Rast, M.I., Vuolo, F., Dello Ioio, R., Galinha, C., Gan, X., Hajheidari, M., Hay, A., Smith, R.S., Huijser, P., Bailey, C.D., and Tsiantis, M. (2014). Leaf Shape Evolution Through Duplication, Regulatory Diversification, and Loss of a Homeobox Gene. Science 343, 780–783.

Vollbrecht, E., Springer, P.S., Goh, L., Buckler Iv, E.S., and Martienssen, R. (2005). Architecture of floral branch systems in maize and related grasses. Nature 436, 1119–1126.

Wallner, E.-S., Edelbacher, N., and Dolan, L. (2026). <em>De novo</em> meristem development in <em>Marchantia polymorpha</em> requires light and an apical auxin signaling minimum. Current Biology 36, 278–289.e275.

Wang, W., Gao, H., Liang, Y., Li, J., and Wang, Y. (2022). Molecular basis underlying rice tiller angle: Current progress and future perspectives. Molecular Plant 15, 125–137.

White, J. (1979). The plant as a metapopulation. Annual review of ecology and systematics 10, 109–145.

Wu, Q., Li, Y., Lyu, M., Luo, Y., Shi, H., and Zhong, S. (2020). Touch-induced seedling morphological changes are determined by ethylene-regulated pectin degradation. Science Advances 6, eabc9294.

Yun, C., Ma, W., Feng, J., and Li, L. (2025). Branching angles in the modulation of plant architecture: Molecular mechanisms, dynamic regulation, and evolution. Plant Communications 6.

Zhang, J., Liu, Z., Farrar, E.J., Li, M., Lu, H., Qu, Z., Chara, O., Mitsuda, N., Sakamoto, S., Xue, F., Shan, Q., Yu, Y., Li, J., Zhu, X., Zhu, M., Shi, J., Ogorek, L.P., Borges, A., Bennett, M.J., Liang, W., Pandey, B.K., Zhang, D., and Persson, S. (2026). Ethylene modulates cell wall mechanics for root responses to compaction. Nature 649, 685–692.

