## Supplementary data for "The branching pattern of *Marchantia polymorpha* is mechanosensitive"

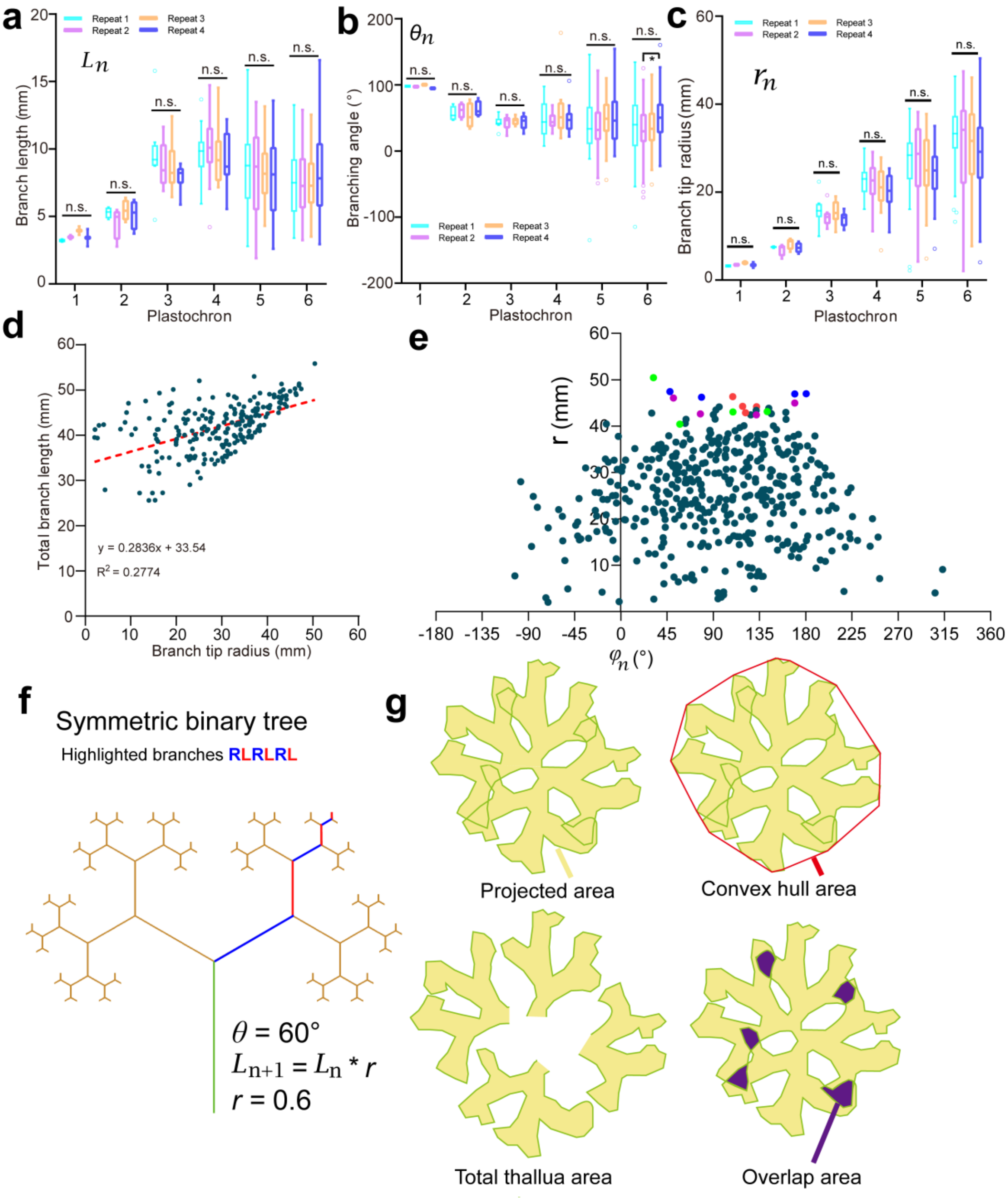


**Figure S1. Morphological reproducibility of *Marchantia* thallus and bifurcation growth model.** **a–c**, Boxplots of branch length (**a**), branching angle (**b**), branch tip radius (**c**), in each plastochron of individual thalli. $*p < 0.05$; n.s., not significant (two-way ANOVA). The lower and upper whiskers extend to the most extreme data points within 1.5 times the interquartile range. The lower boundary, middle line and upper boundary of the box plots represent the 25th percentile, median and 75th percentile, respectively. $n = 2$ (P1), $n = 4$ (P2), $n = 8$ (P3), $n = 16$ (P4), $n \geq 30$ (P5, P6) **d**, Dot plots of total cumulative length of all branches within a branch system against terminal branch tip radius. $n = 220$. **e**, Branch tip radius in each plastochron against origin-to-tip angle of each plastochron. $n = 437$. Dots with different colors indicate the four longest origin-to-tip radii in each thallus. Four thalli of *M. polymorpha* accession Tak-1 were grown on a flat surface containing 0.8% agar (**a–e**). **f,** Theoretical self-avoiding binary tree in two dimensions with branch length scaling factor $r < 1$ and a constant branching angle. Bold lines highlight the same rightward-pointing branch path with alternating turns. **g**, Schematics for obtaining thallus projected area, convex hull area, thallus total area, and overlap area.

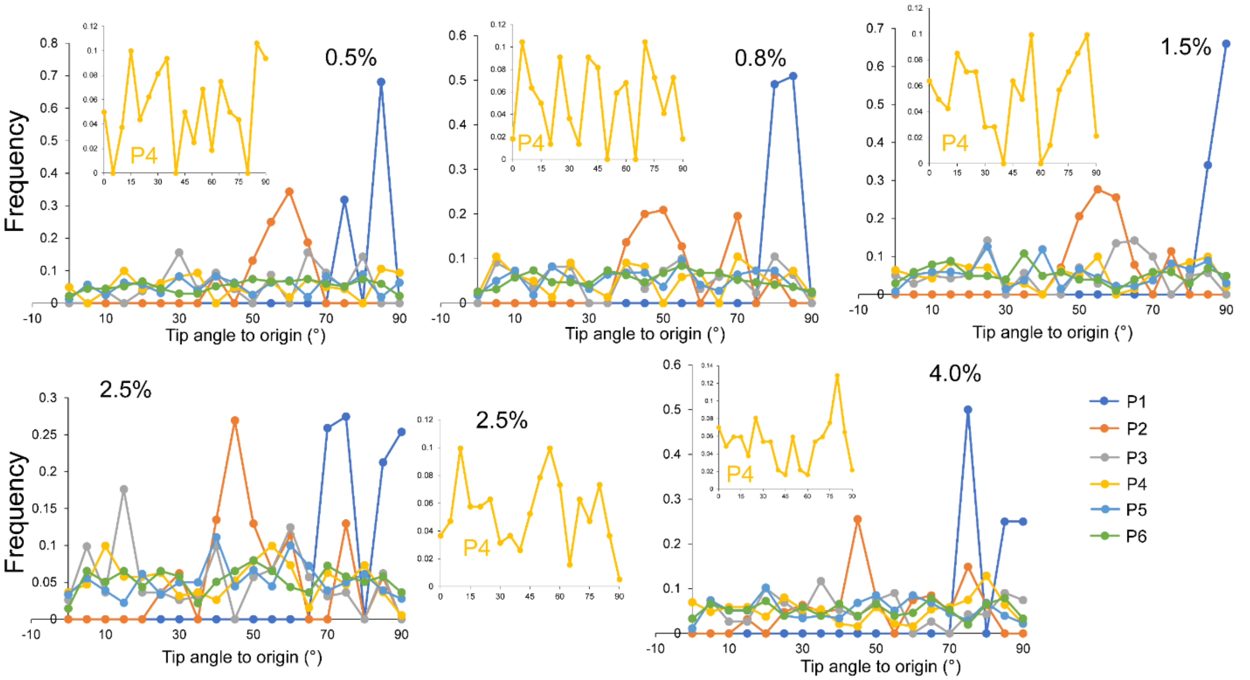


**Figure S2. Distributions of branch tips in each plastochron of *Marchantia* thallus grown on media with different agar concentration.** Angles were binned for every 5°. Inserts are zoom-in panels of P4 origin-to-tip angles, with the near-periodic distribution on 0.8% agar progressively altered and lost along increasing medium stiffness. $n \geq 6$ (P1), $n \geq 12$ (P2), $n \geq 24$ (P3), $n \geq 48$ (P4, P5, P6).

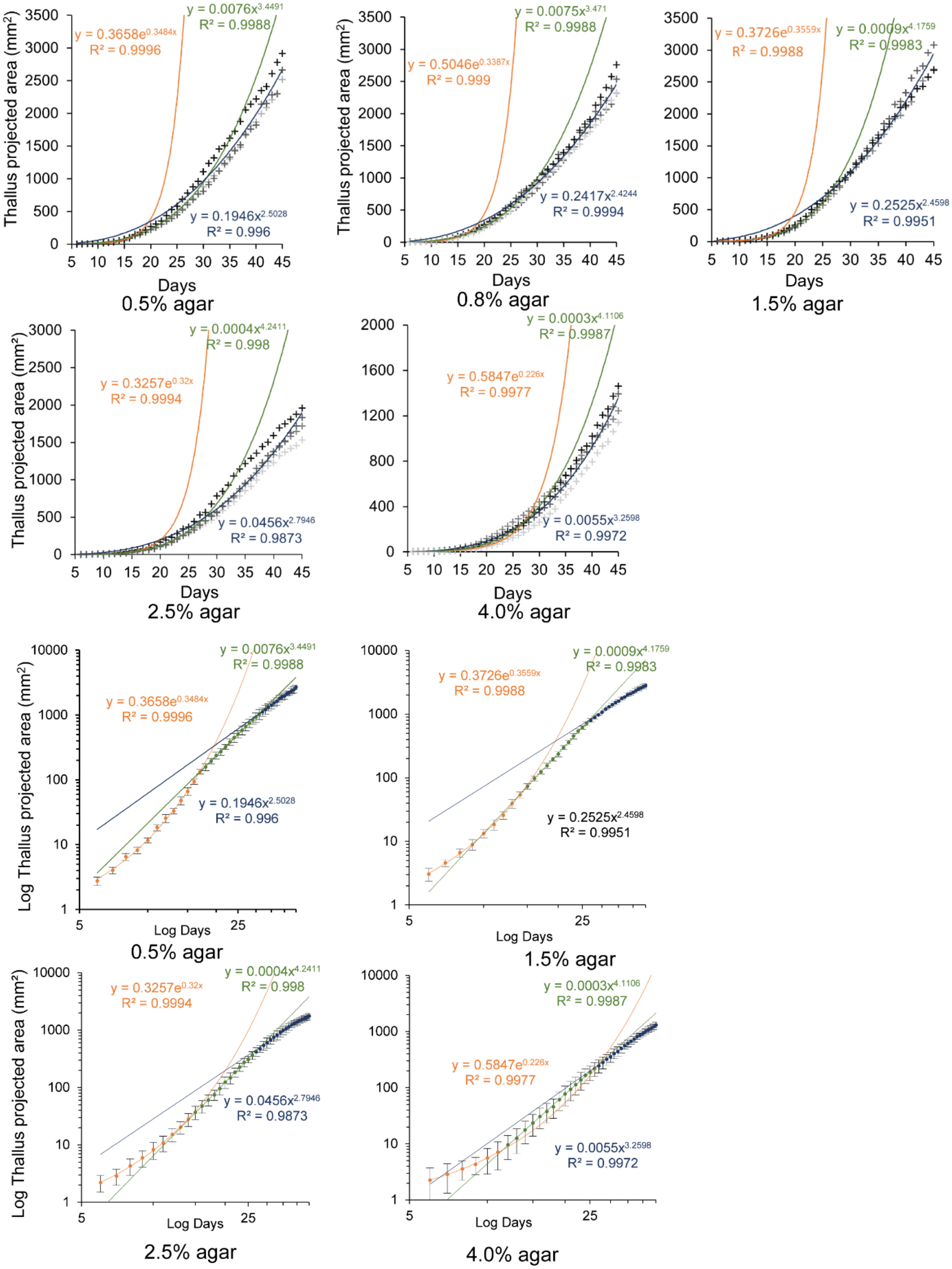


Thallus projected area ($mm^2$)
3500 3000 2500 2000 1500 1000 500 0
$y = 0.3658e^{0.3484x}$
$R^2 = 0.9996$
$y = 0.0076x^{3.4491}$
$R^2 = 0.9988$
$y = 0.1946x^{2.5028}$
$R^2 = 0.996$
5 10 15 20 25 30 35 40 45
Days
0.5% agar

Thallus projected area ($mm^2$)
3500 3000 2500 2000 1500 1000 500 0
$y = 0.5046e^{0.3387x}$
$R^2 = 0.999$
$y = 0.0075x^{3.471}$
$R^2 = 0.9988$
$y = 0.2417x^{2.4244}$
$R^2 = 0.9994$
5 10 15 20 25 30 35 40 45
Days
0.8% agar

3500 3000 2500 2000 1500 1000 500 0
$y = 0.3726e^{0.3559x}$
$R^2 = 0.9988$
$y = 0.0009x^{4.1759}$
$R^2 = 0.9983$
$y = 0.2525x^{2.4598}$
$R^2 = 0.9951$
5 10 15 20 25 30 35 40 45
Days
1.5% agar

Thallus projected area ($mm^2$)
3000 2500 2000 1500 1000 500 0
$y = 0.3257e^{0.32x}$
$R^2 = 0.9994$
$y = 0.0004x^{4.2411}$
$R^2 = 0.998$
$y = 0.0456x^{2.7946}$
$R^2 = 0.9873$
5 10 15 20 25 30 35 40 45
Days
2.5% agar

2000 1600 1200 800 400 0
$y = 0.5847e^{0.226x}$
$R^2 = 0.9977$
$y = 0.0003x^{4.1106}$
$R^2 = 0.9987$
$y = 0.0055x^{3.2598}$
$R^2 = 0.9972$
5 10 15 20 25 30 35 40 45
Days
4.0% agar

Log Thallus projected area ($mm^2$)
10000 1000 100 10 1
$y = 0.3658e^{0.3484x}$
$R^2 = 0.9996$
$y = 0.0076x^{3.4491}$
$R^2 = 0.9988$
$y = 0.1946x^{2.5028}$
$R^2 = 0.996$
5 25
Log Days
0.5% agar

10000 1000 100 10 1
$y = 0.3726e^{0.3559x}$
$R^2 = 0.9988$
$y = 0.0009x^{4.1759}$
$R^2 = 0.9983$
$y = 0.2525x^{2.4598}$
$R^2 = 0.9951$
5 25
Log Days
1.5% agar

Log Thallus projected area ($mm^2$)
10000 1000 100 10 1
$y = 0.3257e^{0.32x}$
$R^2 = 0.9994$
$y = 0.0004x^{4.2411}$
$R^2 = 0.998$
$y = 0.0456x^{2.7946}$
$R^2 = 0.9873$
5 25
Log Days
2.5% agar

10000 1000 100 10 1
$y = 0.5847e^{0.226x}$
$R^2 = 0.9977$
$y = 0.0003x^{4.1106}$
$R^2 = 0.9987$
$y = 0.0055x^{3.2598}$
$R^2 = 0.9972$
5 25
Log Days
4.0% agar

**Figure S3. Projected thallus area at different time points on media with different agar concentrations.** Projected thallus area plotted against days with linear scales and in log-log plots. Values are means ± SD ($N \geq 3$). Exponential and power-low fits were applied to different sections of the data, showing switches between growth regimes. *M. polymorpha* accession Tak-1 was grown on a flat surface of growth medium containing 0.5%, 0.8%, 1.5%, 2.5% and 4.0% agar, from 6 to 45 DAS.

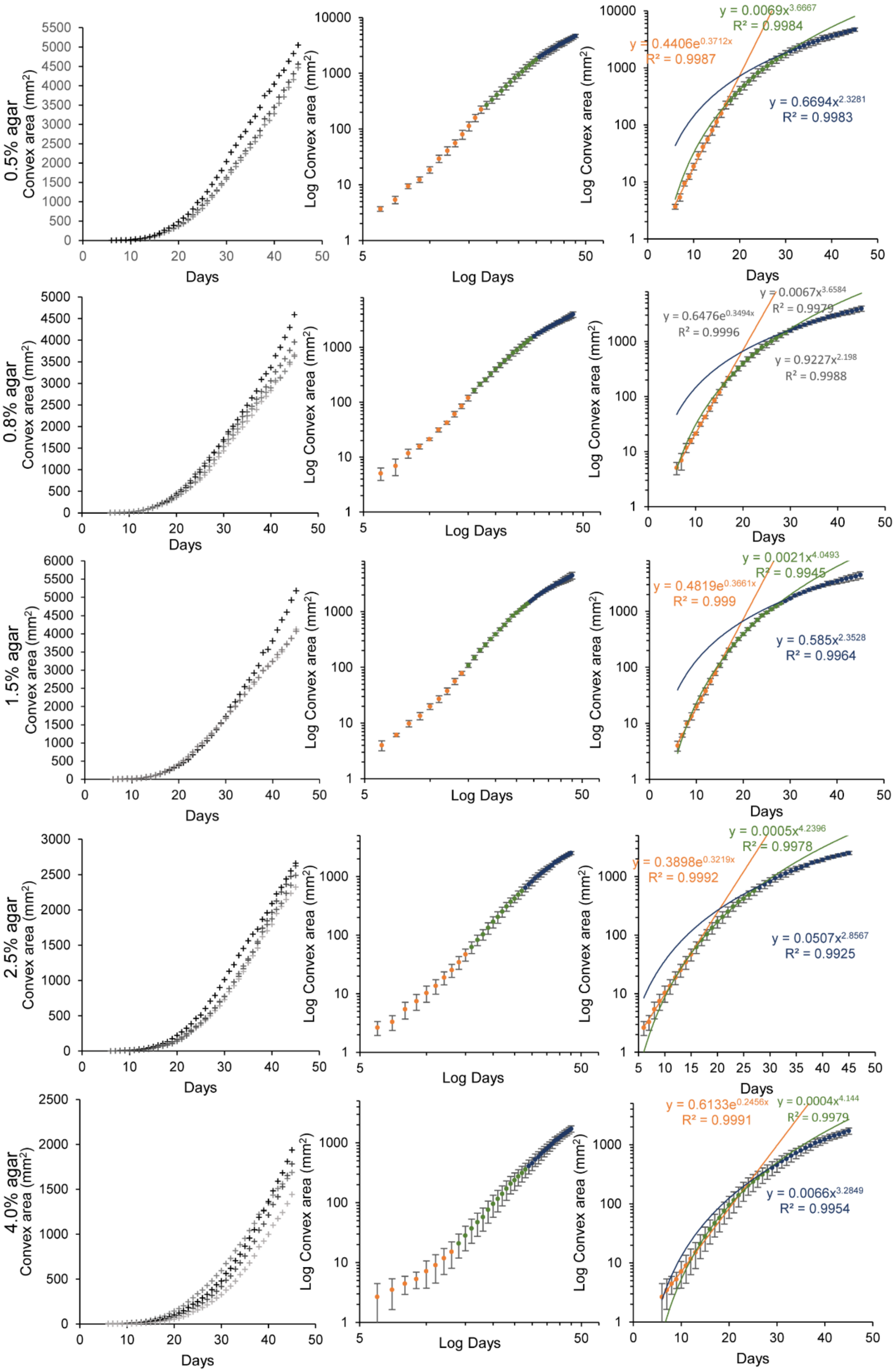

0.5% agar
Convex area ($mm^2$)
5500 5000 4500 4000 3500 3000 2500 2000 1500 1000 500 0
0 10 20 30 40 50
Days
Log Convex area ($mm^2$)
10000 1000 100 10 1
5 50
Log Days
Log Convex area ($mm^2$)
10000 1000 100 10 1
0 10 20 30 40 50
Days
$y = 0.0069x^{3.6667}$
$R^2 = 0.9984$
$y = 0.4406e^{0.3712x}$
$R^2 = 0.9987$
$y = 0.6694x^{2.3281}$
$R^2 = 0.9983$
0.8% agar
Convex area ($mm^2$)
5000 4500 4000 3500 3000 2500 2000 1500 1000 500 0
0 10 20 30 40 50
Days
Log Convex area ($mm^2$)
1000 100 10 1
5 50
Log Days
Log Convex area ($mm^2$)
1000 100 10 1
0 10 20 30 40 50
Days
$y = 0.0067x^{3.6584}$
$R^2 = 0.9979$
$y = 0.6476e^{0.3494x}$
$R^2 = 0.9996$
$y = 0.9227x^{2.198}$
$R^2 = 0.9988$
1.5% agar
Convex area ($mm^2$)
6000 5500 5000 4500 4000 3500 3000 2500 2000 1500 1000 500 0
0 10 20 30 40 50
Days
Log Convex area ($mm^2$)
1000 100 10 1
5 50
Log Days
Log Convex area ($mm^2$)
1000 100 10 1
0 10 20 30 40 50
Days
$y = 0.0021x^{4.0493}$
$R^2 = 0.9945$
$y = 0.4819e^{0.3661x}$
$R^2 = 0.999$
$y = 0.585x^{2.3528}$
$R^2 = 0.9964$
2.5% agar
Convex area ($mm^2$)
3000 2500 2000 1500 1000 500 0
0 10 20 30 40 50
Days
Log Convex area ($mm^2$)
1000 100 10 1
5 50
Log Days
Log Convex area ($mm^2$)
1000 100 10 1
5 10 15 20 25 30 35 40 45 50
Days
$y = 0.0005x^{4.2396}$
$R^2 = 0.9978$
$y = 0.3898e^{0.3219x}$
$R^2 = 0.9992$
$y = 0.0507x^{2.8567}$
$R^2 = 0.9925$
4.0% agar
Convex area ($mm^2$)
2500 2000 1500 1000 500 0
0 10 20 30 40 50
Days
Log Convex area ($mm^2$)
1000 100 10 1
5 50
Log Days
Log Convex area ($mm^2$)
1000 100 10 1
0 10 20 30 40 50
Days
$y = 0.6133e^{0.2456x}$
$R^2 = 0.9991$
$y = 0.0004x^{4.144}$
$R^2 = 0.9979$
$y = 0.0066x^{3.2849}$
$R^2 = 0.9954$

**Figure S4.** Thallus convex hull areas plotted against days of growth on linear scales, on logarithmic scale, and in log-log plots. Values are means ± SD ($N \geq 3$). Exponential and power-low fits were applied to different sections of the data, showing switches between growth regimes. *M. polymorpha* accession Tak-1 was grown on a flat surface of growth medium containing 0.5%, 0.8%, 1.5%, 2.5% and 4.0% agar, from 6 to 45 DAS.

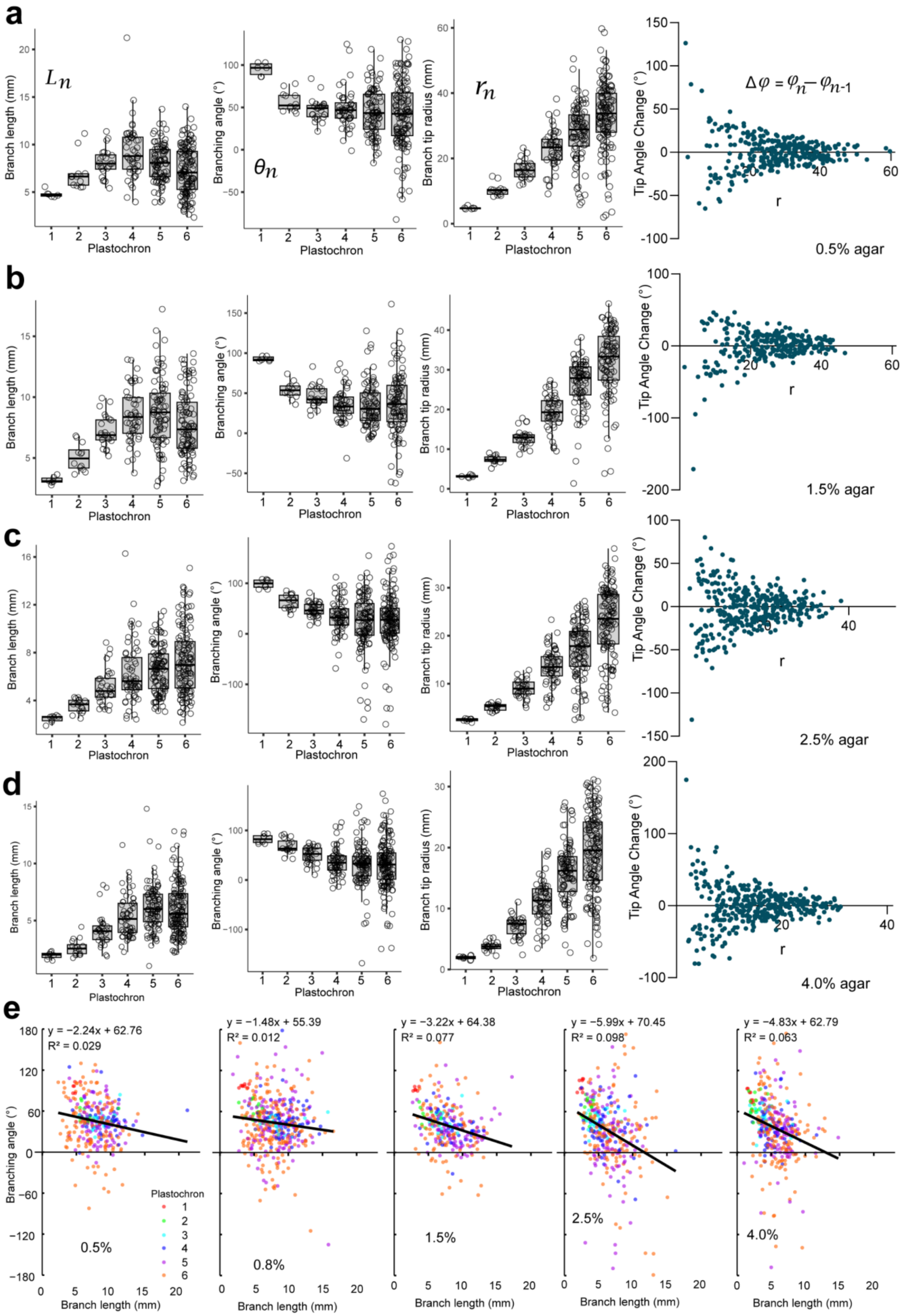

a
$L_n$
Branch length (mm)
20
15
10
5
1 2 3 4 5 6
Plastochron
$\theta_n$
Branching angle (°)
100
50
0
−50
1 2 3 4 5 6
Plastochron
$r_n$
Branch tip radius (mm)
60
40
20
0
1 2 3 4 5 6
Plastochron
$\Delta\varphi = \varphi_n - \varphi_{n-1}$
Tip Angle Change (°)
150
100
50
0
-50
-100
20 40 60
r
0.5% agar
b
Branch length (mm)
15
10
5
1 2 3 4 5 6
Plastochron
Branching angle (°)
150
100
50
0
−50
1 2 3 4 5 6
Plastochron
Branch tip radius (mm)
40
30
20
10
0
1 2 3 4 5 6
Plastochron
Tip Angle Change (°)
100
0
-100
-200
20 40 60
r
1.5% agar
c
Branch length (mm)
16
12
8
4
1 2 3 4 5 6
Plastochron
Branching angle (°)
100
0
−100
1 2 3 4 5 6
Plastochron
Branch tip radius (mm)
30
20
10
1 2 3 4 5 6
Plastochron
Tip Angle Change (°)
100
50
0
-50
-100
-150
40
r
2.5% agar
d
Branch length (mm)
15
10
5
1 2 3 4 5 6
Plastochron
Branching angle (°)
100
0
−100
1 2 3 4 5 6
Plastochron
Branch tip radius (mm)
30
20
10
0
1 2 3 4 5 6
Plastochron
Tip Angle Change (°)
200
100
0
-100
20 40
r
4.0% agar
e
Branching angle (°)
180
120
60
0
−60
−120
−180
$y = −2.24x + 62.76$
$R^2 = 0.029$
0.5%
Plastochron
1
2
3
4
5
6
0 5 10 15 20
Branch length (mm)
$y = −1.48x + 55.39$
$R^2 = 0.012$
0.8%
0 5 10 15 20
Branch length (mm)
$y = −3.22x + 64.38$
$R^2 = 0.077$
1.5%
0 5 10 15 20
Branch length (mm)
$y = −5.99x + 70.45$
$R^2 = 0.098$
2.5%
0 5 10 15 20
Branch length (mm)
$y = −4.83x + 62.79$
$R^2 = 0.063$
4.0%
0 5 10 15 20
Branch length (mm)

**Figure S5. Quantification of branching parameters in the thallus tree structure. a-d**, Branch length, branching angle, branch tip radius, and origin-to-tip angle change in *Marchantia* thalli grown on media containing different agar concentrations: 0.5% (**a**), 1.5% (**b**), 2.5% (**c**), 4.0% (**d**). The lower and upper whiskers of box plots extend to the most extreme data points within 1.5 times the interquartile range. The lower boundary, middle line and upper boundary of the box plots represent the 25th percentile, median and 75th percentile, respectively. **e**, Dot plots of branching angle in each plastochron versus branch length grown on media with different agar concentrations. $N \geq 3$ thalli; $n \geq 6$ (P1), $n \geq 12$ (P2), $n \geq 24$ (P3), $n \geq 48$ (P4), $n \geq 84$ (P5, P6) (**a-e**).

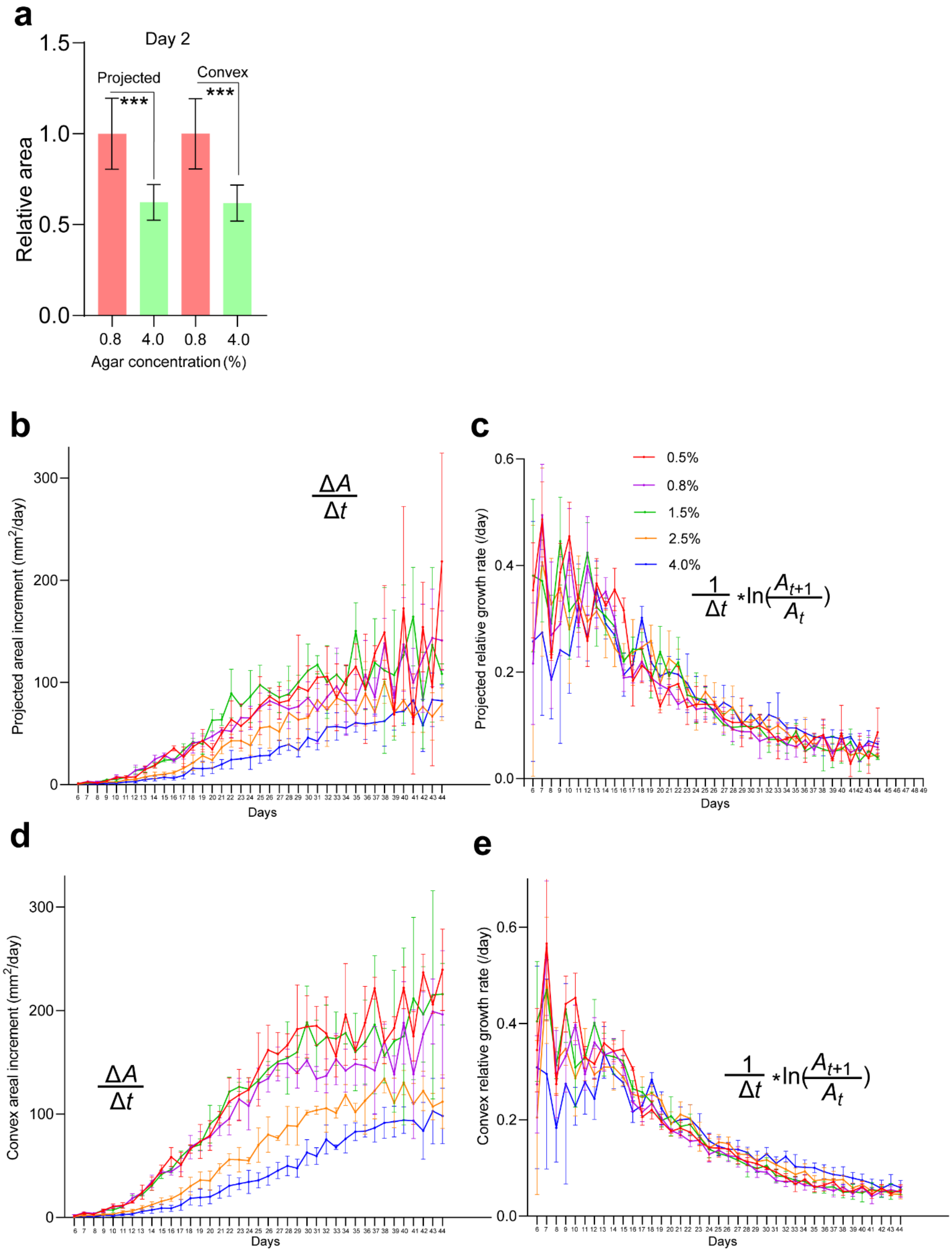


a
Day 2
Projected
Convex
***
***
Relative area
0.0 0.5 1.0 1.5
0.8 4.0 0.8 4.0
Agar concentration (%)

b
Projected areal increment ($mm^2$/day)
0 100 200 300
$\frac{\Delta A}{\Delta t}$
6 7 8 9 10 11 12 13 14 15 16 17 18 19 20 21 22 23 24 25 26 27 28 29 30 31 32 33 34 35 36 37 38 39 40 41 42 43 44
Days

c
Projected relative growth rate (/day)
0.0 0.2 0.4 0.6
0.5%
0.8%
1.5%
2.5%
4.0%
$\frac{1}{\Delta t} * \ln(\frac{A_{t+1}}{A_t})$
6 7 8 9 10 11 12 13 14 15 16 17 18 19 20 21 22 23 24 25 26 27 28 29 30 31 32 33 34 35 36 37 38 39 40 41 42 43 44 45 46 47 48 49
Days

d
Convex areal increment ($mm^2$/day)
0 100 200 300
$\frac{\Delta A}{\Delta t}$
6 7 8 9 10 11 12 13 14 15 16 17 18 19 20 21 22 23 24 25 26 27 28 29 30 31 32 33 34 35 36 37 38 39 40 41 42 43 44
Days

e
Convex relative growth rate (/day)
0.0 0.2 0.4 0.6
$\frac{1}{\Delta t} * \ln(\frac{A_{t+1}}{A_t})$
6 7 8 9 10 11 12 13 14 15 16 17 18 19 20 21 22 23 24 25 26 27 28 29 30 31 32 33 34 35 36 37 38 39 40 41 42 43 44
Days

**Figure S6. Comparison of *Marchantia* growth on different agar concentrations. a**, Relative thallus area on 2 DAS on media with 0.8% and 4.0% agar concentrations. The projected area and the convex hull area on 0.8% agar were normalized as 1, respectively. Values are means ± SD ($n \geq 18$) (Welch’s *t*-test, $***p < 0.001$; n.s., not significant). **b-e**, Growth dynamics of *Marchantia* between 6 and 45 DAS under media with different agar concentrations, 0.5%, 0.8%, 1.5%, 2.5%, 4.0%. Plots of projected thallus areal increment (**b**), projected relative growth rate (**c**), convex areal increment (**d**), convex relative growth rate (**e**). Values are means ± SD ($N \geq 3$).

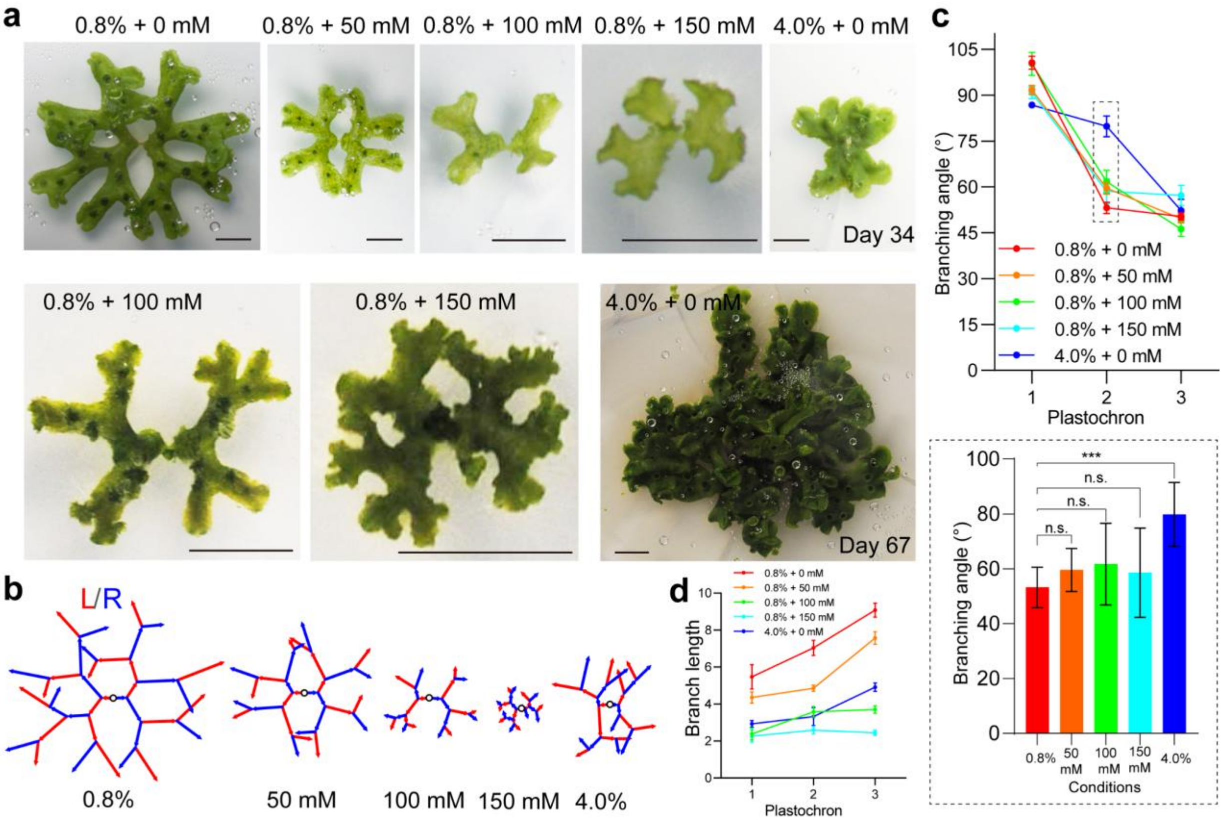


**Figure S7. The effects of water availability on *Marchantia* morphogenesis. a**, Thallus growth on media with different agar concentrations (0.8%, 4.0%), or on 0.8% agar with different sorbitol concentrations (50, 100 and 150 mM), measured at different time points. Scale bar: 1 cm. **b**, Binary tree structure of thallus grown under different conditions. 0.8% agar, 4.0% agar, and 0.8% agar with 50 mM sorbitol, 100 mM sorbitol and 150 mM sorbitol. **c and d**, The quantifications of branching angle of thallus (**c**) and length (**d**) under different conditions. Values are means ± SEM ($N \geq 3$) (One-way AVONA, $***p < 0.001$; n.s., not significant); $n \geq 6$ (P1), $n \geq 12$ (P2), $n \geq 24$ (P3).

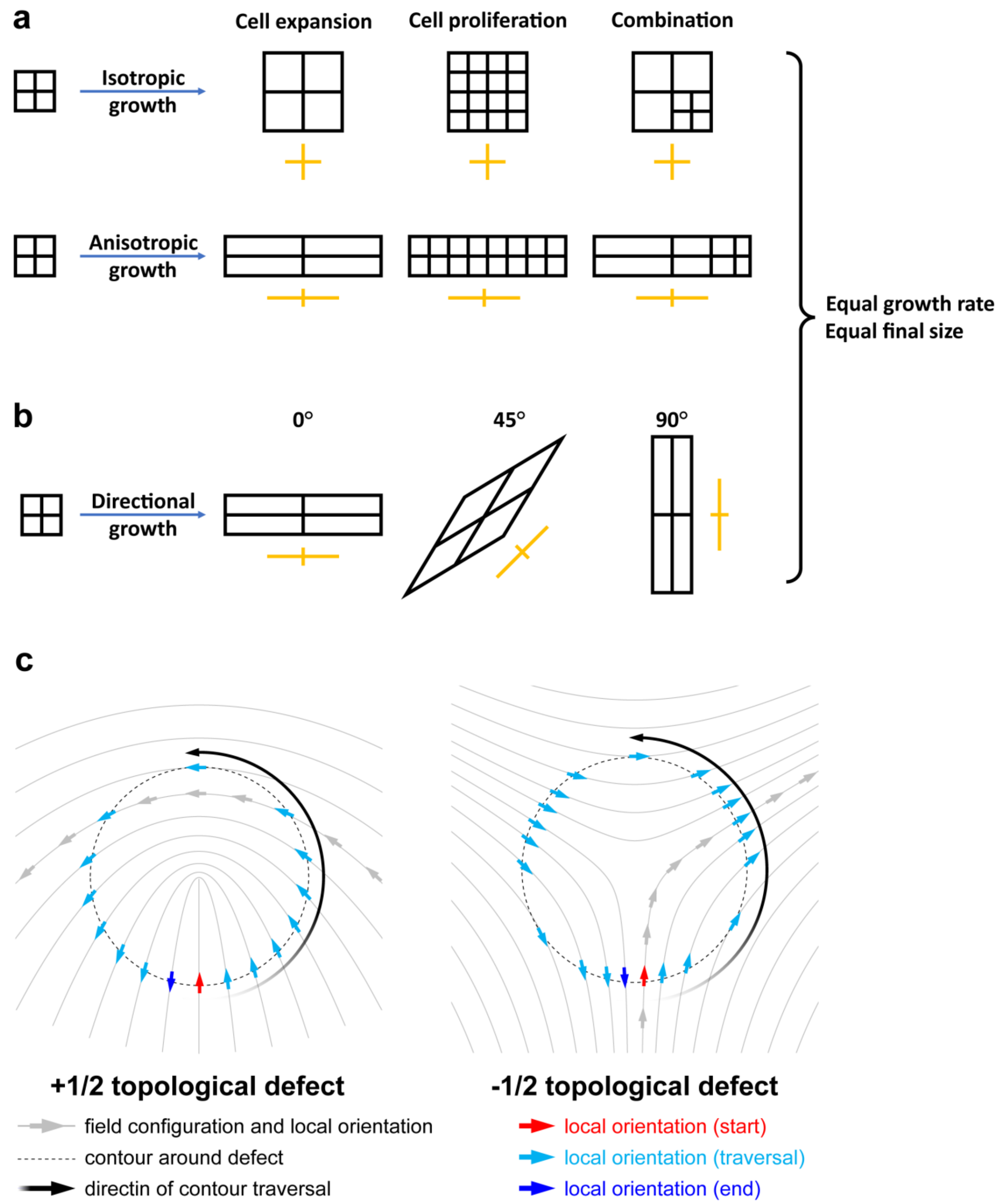


**Figure S8. Illustrations of growth geometry and topology. a**, Tissue growth can be achieved by cell expansion, cell proliferation, and the combination to reach the same final size of the clonal sector by the same areal growth rate. Isotropic growth (above), where the clonal sector grows in the same rate in all directions, preserves the initial tissue geometry while enlarging. Anisotropic growth of a clonal sector (below), with unequal growth rates in different directions, can generate elongated tissue geometry. **b**, Growth with the same anisotropy but different principal growth directions can generate different distortions from the initial tissue geometry. The yellow crosshairs indicate growth anisotropy and principal growth directions. All final tissue sizes in area are equal in (**a**) and (**b**) despite the different modes and directions of growth. **c**, Illustrations of the two half-integer topological defects in the growth field. The two panels show distinct configurations defined by the topological charge, or winding number, of the surrounding field around a defect. Although the growth field discussed in this work has nematic order (apolar) instead of vector order (polar), we use arrows aligned in the field to demonstrate the winding number. (Left) When traversing around a comet-shaped topological defect in the counterclockwise direction (turning left), the arrow that initially points up (red) progressively rotates left, too. Notice the same orientation of the arrows when the contour was traversed halfway. After a full round of traverse, the arrow returns to the original position but only makes half a turn and points down (blue). The same orientation of the arrow rotation and contour traversal is indicated by a positive symbol “+”, and the half a turn defines the topological winding number of $+1/2$. (Right) When traversing around a trefoil-shaped topological defect in counterclockwise direction (turning left), the arrow also makes half a turn, but it rotates in the opposite direction (turning right). This defines a topological defect with a negative winding number of $-1/2$. Grey lines and arrows are local field configurations, with ordered arrows exemplified for one trajectory. Dotted line, closed contour around a defect; black bold arrow, direction of traversal along the closed contour; red arrow, the original local orientation in the field; light blue arrows, the local field orientation along the contour traversal; blue arrow, the end field orientation after one full round of contour traversal.

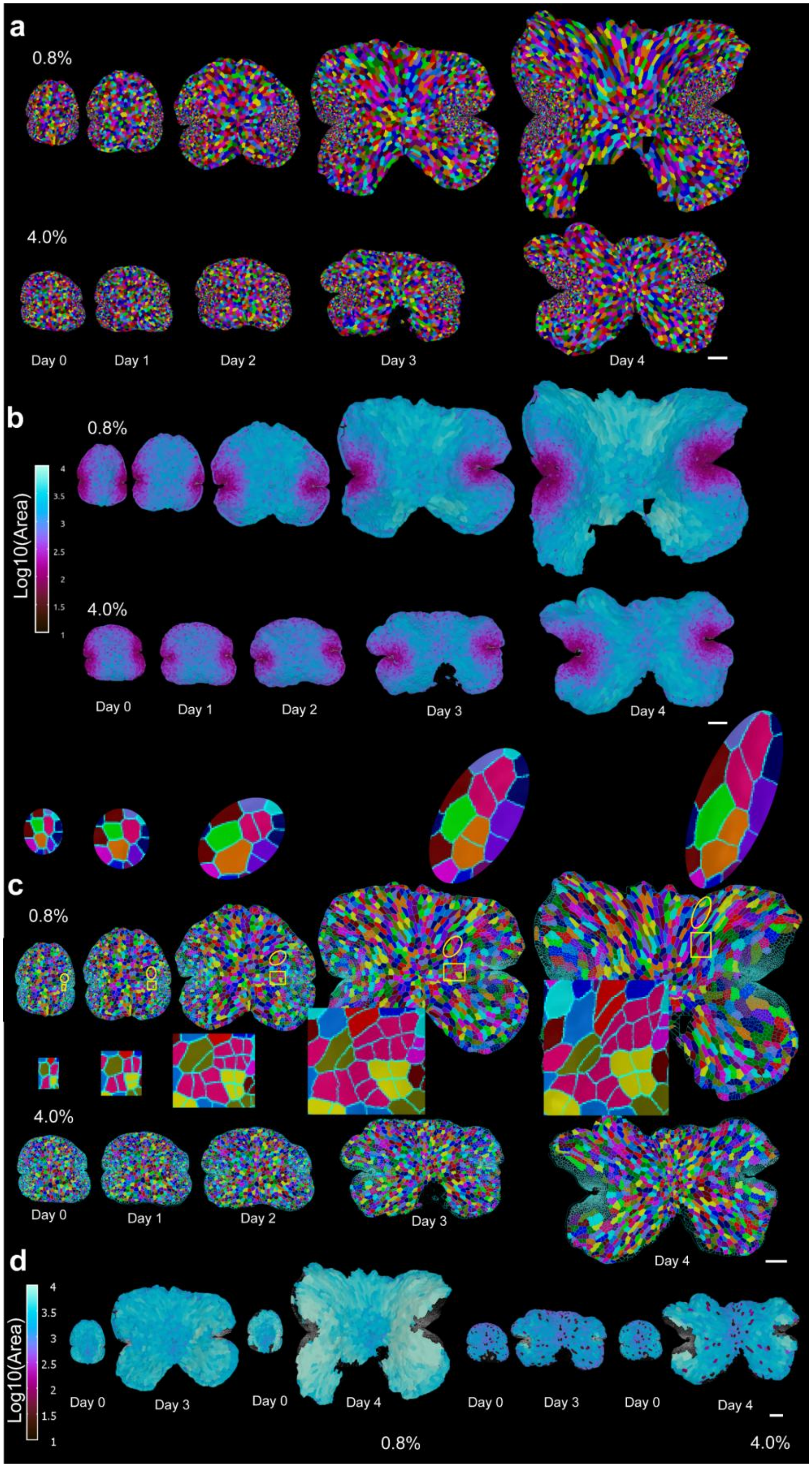

a
0.8%
4.0%
Day 0
Day 1
Day 2
Day 3
Day 4
b
0.8%
Log10(Area)
4
3.5
3
2.5
2
1.5
1
4.0%
Day 0
Day 1
Day 2
Day 3
Day 4
c
0.8%
4.0%
Day 0
Day 1
Day 2
Day 3
Day 4
d
Log10(Area)
4
3.5
3
2.5
2
1.5
1
Day 0
Day 3
Day 0
Day 4
Day 0
Day 3
Day 0
Day 4
0.8%
4.0%

**Figure S9. Cell size in *Marchantia* gemma. a**, Cell segmentation of *Marchantia* thallus. The segmented 3D surface mesh in MorphoGraphX was generated from surface projections of plasma membrane signal. **b**, Heat maps of cell sizes. **c**, Cellular lineage tracing of gemma growth. Colors indicate clonal lineages descended from mother cells at 0 DAS. **d**, Heat maps of clonal sector sizes by lineage, visualized on 0 DAS and 3 or 4 DAS. *Marchantia* was grown on media with 0.8% and 4.0% agar. The confocal images were captured at daily intervals. Scale bar: 200 μm.

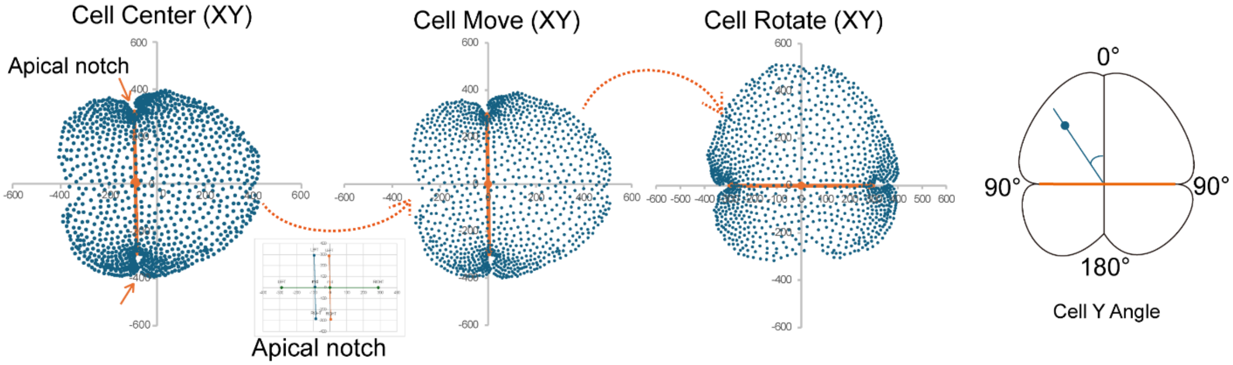


**Figure S10. The alignment of gemma for geometrical analysis.** To normalize gemmae with different orientations, we aligned the line connecting the two apical notches of each gemma as the horizontal axis, thereby bringing all gemmae into a common reference orientation.

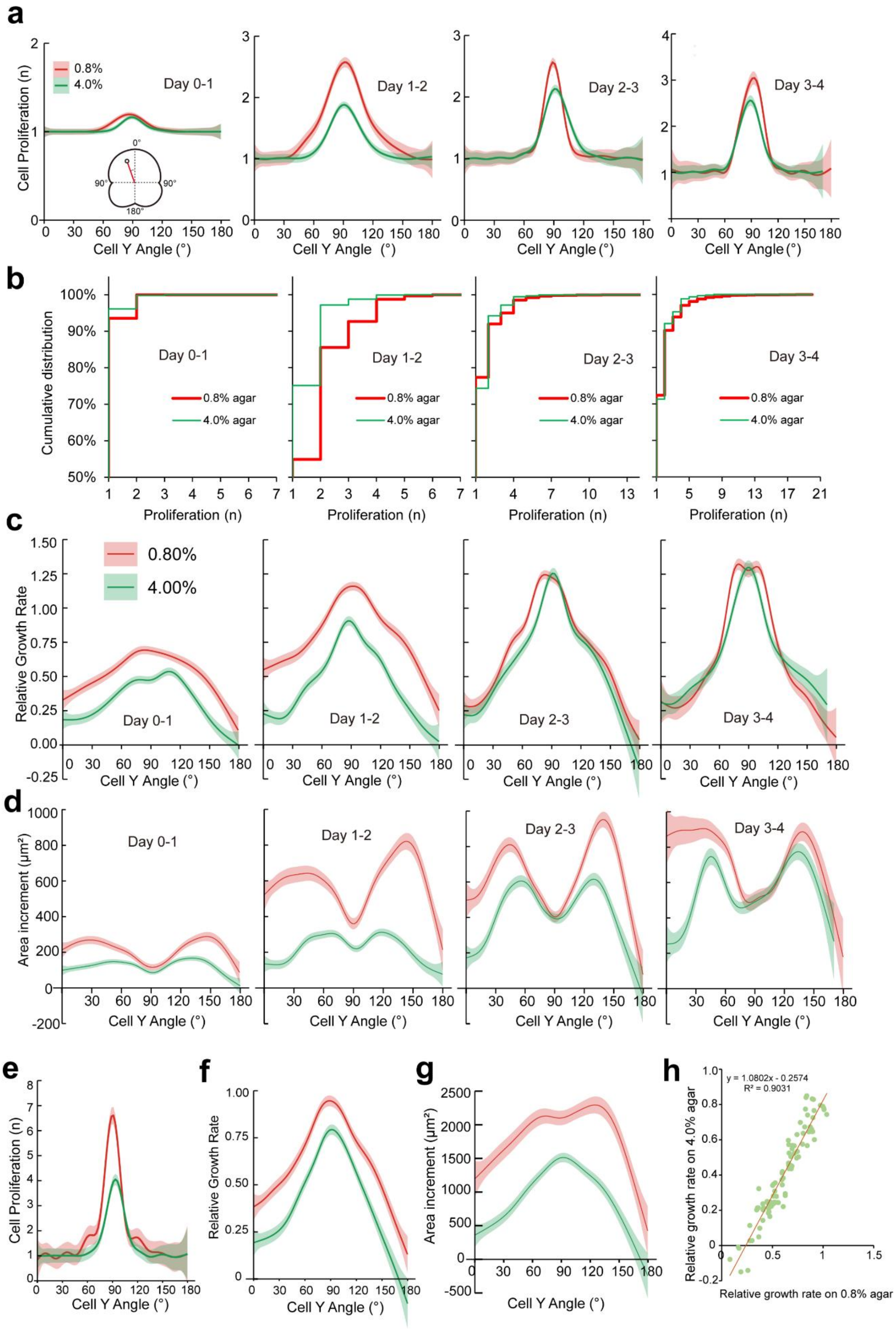

a
Cell Proliferation (n)
2
1
0
0.8%
4.0%
Day 0-1
0°
90°
90°
180°
0 30 60 90 120 150 180
Cell Y Angle (°)
3
2
1
0
Day 1-2
0 30 60 90 120 150 180
Cell Y Angle (°)
3
2
1
0
Day 2-3
0 30 60 90 120 150 180
Cell Y Angle (°)
4
3
2
1
0
Day 3-4
0 30 60 90 120 150 180
Cell Y Angle (°)
b
Cumulative distribution
100%
90%
80%
70%
60%
50%
Day 0-1
0.8% agar
4.0% agar
1 2 3 4 5 6 7
Proliferation (n)
Day 1-2
0.8% agar
4.0% agar
1 2 3 4 5 6 7
Proliferation (n)
Day 2-3
0.8% agar
4.0% agar
1 4 7 10 13
Proliferation (n)
Day 3-4
0.8% agar
4.0% agar
1 5 9 13 17 21
Proliferation (n)
c
Relative Growth Rate
1.50
1.25
1.00
0.75
0.50
0.25
0.00
-0.25
0.80%
4.00%
Day 0-1
0 30 60 90 120 150 180
Cell Y Angle (°)
Day 1-2
0 30 60 90 120 150 180
Cell Y Angle (°)
Day 2-3
0 30 60 90 120 150 180
Cell Y Angle (°)
Day 3-4
0 30 60 90 120 150 180
Cell Y Angle (°)
d
Area increment (μm²)
1000
800
600
400
200
0
-200
Day 0-1
30 60 90 120 150 180
Cell Y Angle (°)
Day 1-2
30 60 90 120 150 180
Cell Y Angle (°)
Day 2-3
30 60 90 120 150 180
Cell Y Angle (°)
Day 3-4
30 60 90 120 150 180
Cell Y Angle (°)
e
Cell Proliferation (n)
8
7
6
5
4
3
2
1
0
0 30 60 90 120 150 180
Cell Y Angle (°)
f
Relative Growth Rate
1.00
0.75
0.50
0.25
0
0 30 60 90 120 150 180
Cell Y Angle (°)
g
Area increment (μm²)
2500
2000
1500
1000
500
0
-500
0 30 60 90 120 150 180
Cell Y Angle (°)
h
Relative growth rate on 4.0% agar
1.0
0.8
0.6
0.4
0.2
0
-0.2
$y = 1.0802x - 0.2574$
$R^2 = 0.9031$
0 0.5 1 1.5
Relative growth rate on 0.8% agar

**Figure S11. Quantifications of cell proliferation and expansion. a-d**, Quantifications of cell growth per day of the gemma surface in a given angular sector under 0.8% and 4.0% agar conditions at different time points. Cell proliferation per day (**a**). Cumulative distribution of cell division (**b**). Cellular relative growth rate per day (**c**). Cell area increment per day (**d**). Cell Y angle is defined as the angle between the vector from gemma center to the cell center and the upward vertical direction. The basal stalk is assigned as 180° and the opposite direction (tip) is defined as 0°. Data represent 2 gemmae ($n \geq 1882$ cells for 0-1, 1-2, and 2-3 DAS intervals) and 1 gemmae ($n \geq 1796$ cells for 3-4 DAS) (**a-d**). **e-g**, Quantification of the corresponding metrics in clonal sectors against cell Y angle revealed by cell tracking. Cell proliferation from 0 to 3 DAS (**e**), relative growth rate per day (**f**), area increment from 0 to 3 DAS (**g**). **h**, The relative cellular growth rate on 0.8% agar mediums against that on 4.0% agar. The shaded areas indicate 95% confidence intervals (**a, c, d, e, f, g**). Data represent 2 gemmae ($n \geq 1786$ cells from 0-3 DAS intervals) (**e-g**).

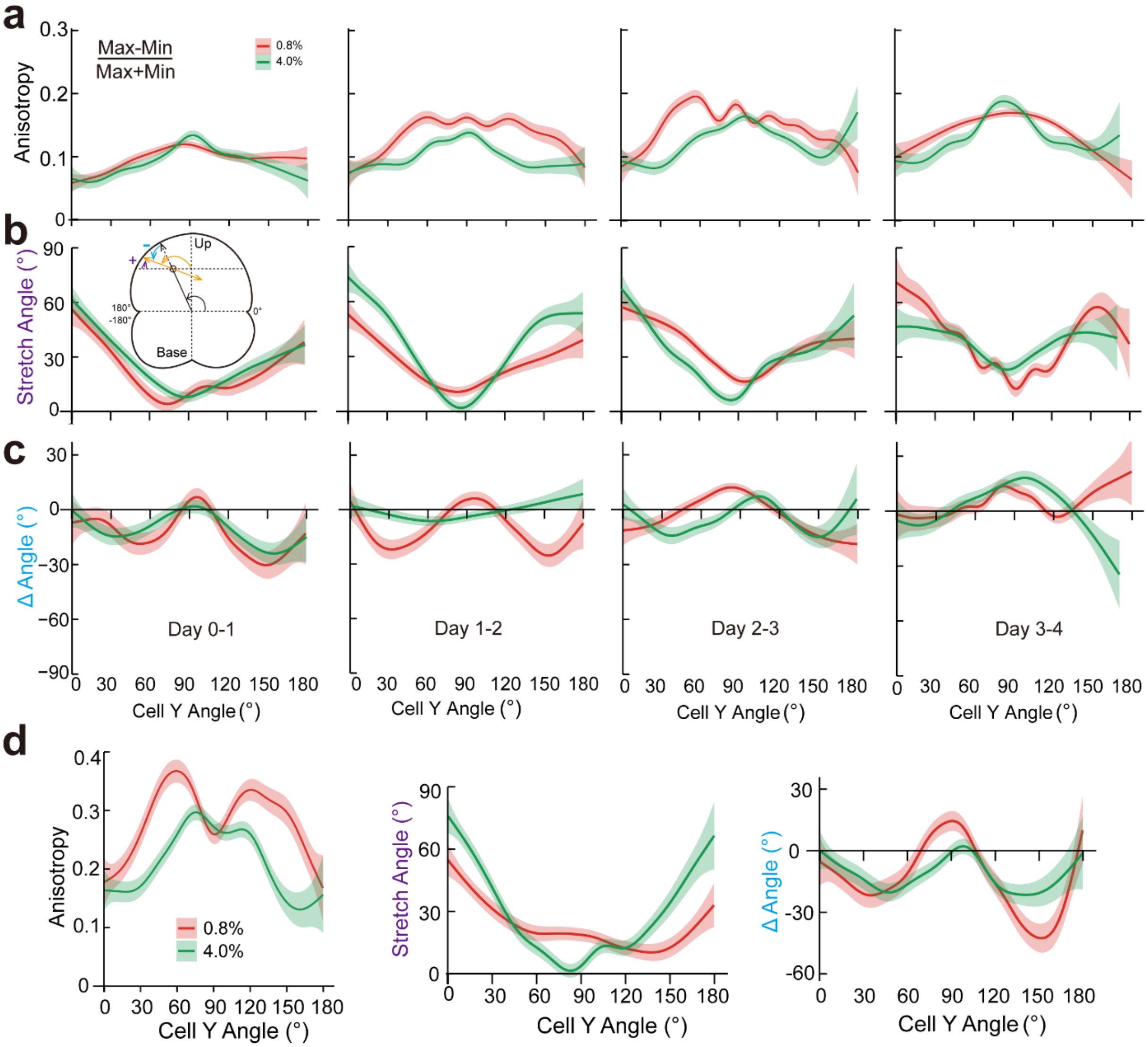


**Figure S12. Quantification of cellular and clonal sector growth direction. a-c**, Quantification of cellular growth direction per day. Plots of cellular growth anisotropy versus cell Y angle (**a**), relationship between cell stretch angle and cell Y angle (**b**), and angular difference (Δ angle) (**c**). The absolute stretch angle is defined as the angle between the cell elongation direction and horizontal axis (range: 0-90°). Δ angle measures the difference between the cell elongation direction and cell radial position from thallus center. The negative Δ angle indicates that the cell elongation direction is oriented toward the apical notch compared to cell horizontal radical direction, whereas positive values indicate divergence away from the apical notch.

In the schematic illustration, the black circle represents the position of an individual cell. The cell horizontal radical angle is defined as the angle between the vector from gemma center to the cell center and the right horizontal axis, shown as black arrow (range: -180° to 180°). The cell elongation angle is defined relative to the same horizontal reference, shown as the orange arrow (range: -180° to 180°). The Δ angle (blue arrow) represents the difference between the cell elongation angle and the horizontal radial angle (elongation angle – radial angle). Cell Y angle is defined as the angle between the vector from gemma center to the cell center and the upward vertical direction (range: 0°-180°). Data represent 2 gemmae ($n \geq 1880$ cells for 0-1, 1-2, and 2-3 DAS intervals) and 1 gemmae ($n \geq 1791$ cells for 3-4 DAS) and the shaded areas indicate 95% confidence intervals.

**d**, Lineage tracing reveals differences of clonal sector growth anisotropy between conditions from 0 to 3 DAS. Plots of clonal sector growth anisotropy, stretch angle and $\Delta$ angle, against cell Y angle. Data represent 2 gemmae ($n \geq 1776$ from 0-3 DAS intervals).
